# Oxidative stress-induced mitochondrial protein degradation and peptide release

**DOI:** 10.64898/2026.12.09.772524

**Authors:** Jesper F. Havelund, Malgorzata Heidorn-Czarna, Olivier Van Aken, Veit Schwämmle, Allan G. Rasmusson, Ian Max Møller

## Abstract

It has been proposed that peptides released from oxidatively stressed mitochondria into the cytosol may be components of mitochondrial retrograde signaling. We tested this hypothesis by studying the turnover of mitochondrial proteins in vitro during short-term (15 min) incubation of mitochondria isolated from potato tubers (Solanum tuberosum L.). We found that 66 proteins contained peptides modified under oxidative stress conditions, but not under control conditions. The modified proteins represented a wide range, including respiratory complexes, tricarboxylic acid cycle enzymes, and ROS-detoxifying enzymes. Many peptides were released from mitochondria during incubation, and even more in the presence of the pore-forming peptide alamethicin. Especially peptides from proteins in the mitochondrial matrix and inner mitochondrial membrane (IMM) were released in the presence of alamethicin, consistent with the formation of large pores in the IMM. Twice as many peptides appeared from matrix and IMM proteins during oxidative stress treatment, pointing to accelerated protein turnover. When we matched sequences of released peptides from respiratory chain components with their parent proteins (with known IMM orientation), we could identify the initial site of peptide release—matrix, IMM, intermembrane space, or cytosol/medium. The location of the cleavage site and its sequence signature also allowed us to predict which known mitochondrial proteases were likely responsible. We conclude that isolated mitochondria respiring in vitro over 15 min show detectable protein turnover. This turnover is greatly accelerated during oxidative stress, leading to the release of many peptides—particularly from OXPHOS complexes—that are potential retrograde signals to the nucleus.

## Introduction

The production of reactive oxygen species (ROS) is an unavoidable consequence of aerobic metabolism, and the rate of production is usually higher under stress conditions. One of the major sites of ROS production in eukaryotic cells is the mitochondria, especially in non-green cells and in green cells in darkness (Foyer and Noctor 2003). In plant mitochondria, superoxide is produced at several sites in the electron transport chain (ETC) – in complexes I, II and III - and probably also in the matrix by analogy with mammalian mitochondria (Møller 2001, Brand 2010, Belt et al. 2017). ROS accumulation can lead to oxidative modifications of a wide range of cellular components – proteins, lipids, DNA and carbohydrates. The mitochondria have three levels of defence against the negative effects of oxidative damage (Møller 2001). The first level is avoidance where the input and output of electrons into the ETC is adjusted to ensure that the critical components are kept relatively oxidized to limit transfer of electrons to oxygen. The second level of defence comprises enzymes removing ROS, such as superoxide dismutase, the ascorbate-glutathione cycle, etc. Finally, if the first two levels fail to control the ROS level, damage occurs that needs to be repaired (Møller et al. 2007). Proteolytic enzymes, some of which are ATP-dependent, that recognize and remove oxidatively oxidized proteins are part of this third level of defence (Janska et al. 2010, Kwasniak et al. 2012, Heidorn-Czarna et al. 2022).

As a consequence of oxidative damage, among other factors, mitochondrial proteins are steadily replaced with newly synthesized copies. Under normal growth conditions the turnover rate of mitochondrial proteins in Arabidopsis cell cultures were found to vary more than 50-fold from virtually no turnover to 53% per day (Nelson et al. 2013, Huang et al. 2020). In contrast, stress treatment will increase the protein turnover rates. Sweetlove et al. (2002) incubated Arabidopsis cell cultures under control and oxidative stress conditions (the growth medium supplemented with hydrogen peroxide, menadione or antimycin A) for 16 h. Under oxidative stress conditions 12 proteins decreased in amount relative to control conditions, including the alpha and beta subunits of the ATP synthase (complex V), two subunits of the NADH dehydrogenase (complex I), and several prominent redox enzymes such as superoxide dismutase, 2-oxoglutarate dehydrogenase, and aconitase. They also identified breakdown products of 15 proteins, including the alpha and beta subunits of the ATP synthase and aconitase, which is consistent with the decrease in the amount of the full-sized proteins. In addition, they observed a more than doubling of ATP-dependent protease activity in the isolated mitochondria.

Other mechanisms for mitochondrial turnover include autophagy (mitophagy), which is induced by for instance prolonged darkness and senescence and seems to be correlated with loss of mitochondrial membrane potential (Li et al. 2014). However, treatment with hydrogen peroxide or antimycin A does not seem to efficiently induce mitophagy in plants, suggesting that ROS production in itself may not be a key trigger for plant mitophagy (Kacprzak and Van Aken 2022).

Oxidized proteins are common in plant mitochondria. In wheat leaves, the level of protein carbonylation was higher in the mitochondria than in the peroxisomes and the chloroplasts (Bartoli et al. 2004). The general level of protein carbonylation is about 4 nmol/mg protein equivalent to 0.2 carbonyl group per 50 kDa protein molecule. Thus, in stressed tissues a significant proportion of all proteins are carbonylated. Kristensen et al. (2004) identified 20 matrix proteins that had probably been carbonylated in vivo while a further 31 proteins were carbonylated by an in vitro oxidative stress treatment.

It is important to recognize that ROS can also be part of signaling networks to the nucleus (Gadjev et al. 2006, Mittler et al. 2011, Møller et al. 2021) where hydrogen peroxide is one possible signal (Mittler et al. 2011, Vestergaard et al. 2012). For instance, it has been shown that reactive oxygen produced by chloroplasts or mitochondria are important components of organelle-to-nuclear ‘retrograde’ signaling (Exposito-Rodriguez et al. 2017, Khan et al. 2024). Mitochondrial retrograde signalling can be triggered by a variety of stress conditions such as low oxygen levels (Bui et al. 2020). The accumulation of unfolded proteins in the mitochondria leads to a mitochondrial unfolded protein response UPR^mt^ (Wang and Auwerx 2017). The mitochondrial retrograde response and UPRmt signalling overlap, at least partly, and regulate common target genes such as alternative oxidases and mitochondrial heat shock proteins (Kacprzak et al. 2020). One of the key regulators is the ANAC017 transcription factor and its homologs, which are anchored in the endoplasmic reticulum and can relocate via proteolytic cleavage to the nucleus to regulate gene expression (De Clercq et al. 2013, Ng et al. 2013). The precise mechanism for mitochondrial retrograde signaling in plants has not been identified yet, though mitochondrial ROS production is likely an important factor (Khan et al. 2024).

It has been proposed that peptides released from oxidatively stressed mitochondria into the cytosol may be components of mitochondrial retrograde signaling (Møller and Sweetlove 2010). As a first step towards testing this hypothesis, we have quantified and identified peptides produced in and released from isolated potato tuber mitochondria (POM) incubated under conditions with strongly increased ROS production. We find that many proteins are modified during short-term incubation of POM and that a large number of peptides are released. We have identified the parent proteins, the site of peptide release and the putative proteases responsible for the release of some of the peptides.

## Materials and Methods

### Materials

We obtained 500 µl capacity 10K spin filters (Cat. no.: UFC5003xx) from Merck Millipore, ReproSil-Pur C18-AQ-3 μm column material (Cat. no.: r13.aq) from Dr. Maisch, TSK-gel Amide 80 resin from Tosoh Bioscience, Japan, C8 sorbent (Cat. no.: 2214, 3M) from EmporeTM, Poros R2 and R3 column material (Cat. no.: 1-1128 and 1-1339) from Applied BiosystemsMurashige and Skoog basal medium (Murashige and Skoog, 1962) supplemented with 88 mM sucrose, 0.9 μM 2,4-dichlorophenoxy-acetic acid, 3 μM thiamine, 0.5 mM myo-inositol and 2 mM Pi (pH 5). All other reagents were purchased from Sigma-Aldrich, in at least HPLC-grade quality.

### Isolation of mitochondria

Highly purified mitochondria were isolated from dormant potato tubers (Solanum tuberosum L. cv. Folva) as described in Havelund et al. (2014) and Salvato et al. (2014).

### Oxygen consumption and peptide release

Respiration was measured as oxygen consumption in a 1 ml Clark Oxygen Electrode (Rank Brothers, Cambridge, UK) at 25°C. Isolated mitochondria (80 µg protein; quantified by Qubit assay, Invitrogen, in 800 µl reaction medium (150 mM KCl, 5 mM KH_2_PO_4_, 10 mM MOPS (pH 7.2), 2.5 mM MgCl_2_) were used for the experiments. Final concentration of the added substrates and ATP were: 20 mM malate, 10 mM 2-oxoglutarate, 1 mM succinate, 1 mM NADH and 0.5 mM ATP. Co-factors were added at the following final concentrations: 100 µM thiamine pyrophosphate, 0.4 mM coenzyme A, 0.25 mM ADP and 1 mM NAD^+^. Final concentrations of the remaining added reagents were: 1 mM methyl viologen (MV; the herbicide paraquat), 1 mM potassium cyanide (KCN), 1 µM antimycin A and 20 µg/ml AlaM. After treatment the reaction medium containing the mitochondria were recovered from the electrode chamber and centrifuged at 14,000 g for 5 min. The supernatant containing the released peptides were further centrifuged at 14,000 g on a 10 kDa cut-off spin filter before the flow though was reverse phase up-concentrated and analysed by LC-MS. Five biological replicates from the pellet data were analyzed and three from the released peptide data (Fig. 1).

**Figure 1.**
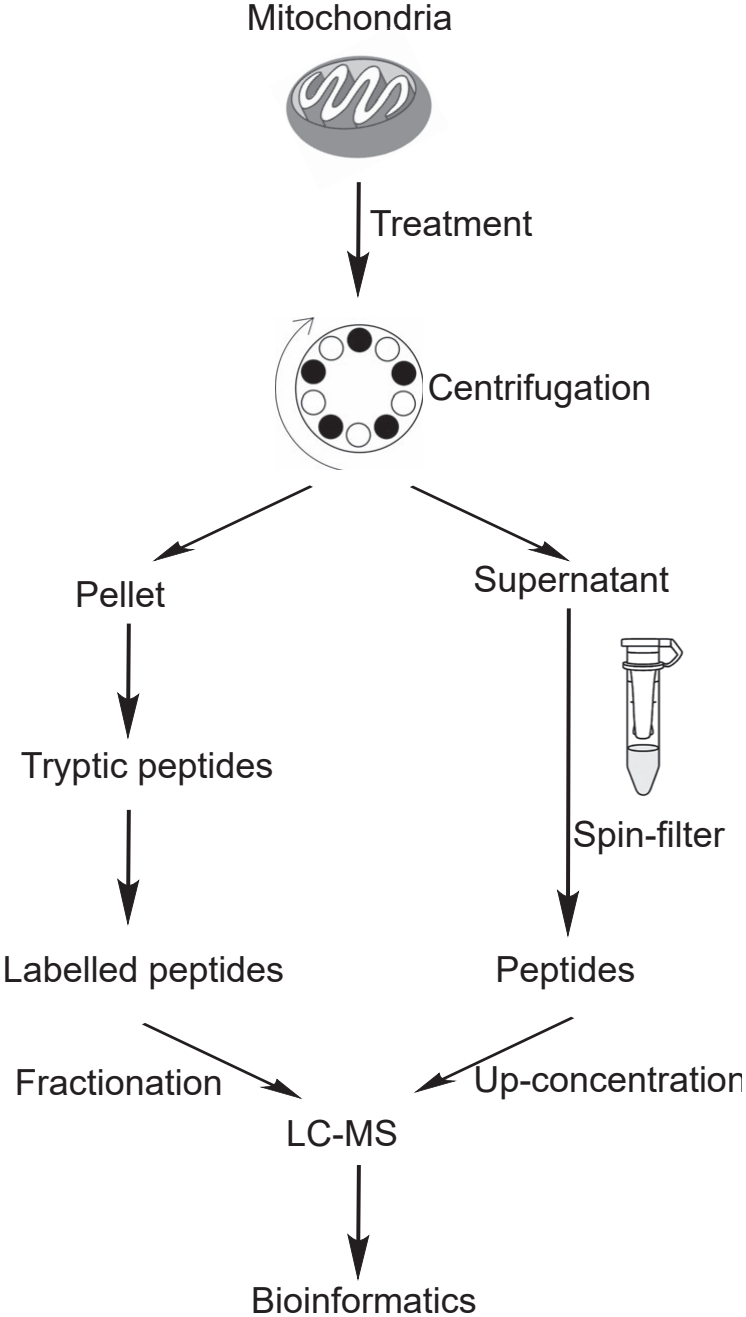
Flow diagram for the treatment and proteomic quantification and identification. Isolated mitochondria from potato tubers were treated under three different conditions (control, FCCP or MV + KCN). The mitochondria were pelleted by centrifugation and the supernatant fractionated on a spin-filter allowing only molecules <10 kDa to pass through. The flow-through was up-concentrated by micro-column reverse phase chromatography before analysis by LC-MS and bioinformatic identification. The mitochondrial pellet was digested using trypsin and the resulting peptides iTRAQ labelled before the different treatments were pooled and the peptides separated by HILIC. The peptides were finally analyzed with LC-MS and identified using bioinformatics.

### Oxyblot

Protein carbonylation was quantified using the gel-based OxyBlot kit (Merck Millipore) as described before (Wrzesinski et al., 2014).

### Digestion and iTRAQ labelling

The protein pellet was resuspended in 50 µl lysis buffer (4% (w/v) sodium dodecyl sulfate (SDS), 20 mM triethylammonium bicarbonate (TEAB) pH 8.5, 0.1 M DTT (dithiothreitol). The proteins were digested on-filter using trypsin as described in León et al, (2013), as well as SDS, sodium deoxycholate (SDC) and urea. The resulting peptides were labeled with iTRAQ according to the manufacturer’s instructions (AB Sciex) before pooling the samples from the different treatments.

### Peptide fractionation

The samples containing the peptides were lyophilized and resuspended in 0.1% trifluoroacetic acid (TFA) in 90% acetonitrile (ACN) and loaded onto an Agilent 1200 chromatography system (Agilent Technologies) running in hydrophilic interaction liquid chromatography (HILIC) (Palmisano et al., 2010) mode with the following buffer composition (A buffer: 0.1% TFA, B buffer: 0.1% TFA, 90% ACN). The column (320 μm inner diameter, 17 cm long) was in-house packed with TSK-gel Amide 80 resin (Tosoh Bioscience, Japan). Samples were loaded with a flow of 12 μl/min 100 % before the flow was decreased to 6 μl/min and B-buffer concentration decreased to 95%. The peptides were fractionated using an analytical gradient from 95-60% for 24 min. Fractions were collected every minute at absorbance level over 500 absorbance units (AU) and every 5 min otherwise using a UV detector measuring at 214 nm. All fractions were lyophilized before analysis by LC-MS/MS.

### Reverse phase micro-column purification/up-concentration of released peptides

A small plug of C8 material was inserted into the constricted end of a P200 tip before the tip was cut for a 1 ml syringe to fit in the other end. The reverse phase column material, a 50/50 mixture of reverse phase Poros R2 and R3 (Applied Biosystems) was packed into the tip in 100% ACN by applying pressure using a 1 ml syringe. The micro-column of 20 mm in length was washed using 100 µl ACN before equilibrating using 2×100 µl loading buffer (0.1% TFA). The sample in an acidic buffer was loaded onto the micro-column before it was washed twice with 100 µl of loading buffer. The peptides were eluted with 50 μl elution buffer (0.1% TFA, 70% ACN). The eluted sample was finally lyophilized.

### LC-MS/MS

Samples containing peptides were resuspended in 5 µl 0.1% formic acid and loaded on an EASY nLC system (Thermo Fisher Scientific) set up with two columns. Both the pre-column (100 μm inner diameter, 2 cm long) and the analytical column (75 μm inner diameter, 15 cm long) were in-house packed with C18 ReproSil reverse-phase material in fused silica. The flow of 250 nl/min was delivered and the peptides were separated using a 55 min gradient from 0-38% B buffer before washing with 100% B for 12 min (A buffer: 0.1% formic acid, B buffer: 0.1% formic acid, 90% acetonitrile). The flow from the analytical column was either coupled to an LTQ Orbitrap Velos Pro mass spectrometer (Thermo Fisher Scientific) for the analysis of released peptides or Q-Exactive Plus (Thermo Fisher Scientific) for the analysis of the digested pellets. The instruments were operated in positive ion mode with data-dependent acquisition. The Velos main settings were as follows: A full ion scan (from 350–1650 m/z) was acquired at resolution of 30,000 before the 10 most intense precursor ions with charge states larger than +1 and intensity above 15000 counts were selected for collision-induced disassociation (CID) fragmentation using a normalized collision energy of 35 %. Former target ions selected for fragmentation were dynamically excluded for 30 s. The Q-Exactive was operated with the following main settings: A full ion scan (from 400–1200 m/z) was acquired at resolution of 70,000 before the 12 most intense precursor ions with charge states larger than +1 were selected for higher-energy C-trap dissociation (HCD) fragmentation using a normalized collision energy of 34 % prior to detection in the Orbitrap with a resolution of 17,500. Former target ions selected for fragmentation were dynamically excluded for 20 s.

### Data processing

The raw files were analyzed using Proteome discover v1.4 (Thermo Scientific) and searched against a database containing the *Solanum tuberosum* entries from NCBI and the potato protein database (http://solanaceae.plantbiology.msu.edu/pgsc_download.shtml) using an in-house MASCOT server (v2.3.02, Matrix Science Ltd.). Database searches were performed with the following parameters: trypsin as enzyme, precursor mass tolerance of 10 ppm, fragment mass tolerance of 0.05 Da for HCD and 0.6 Da for CID, carbamido-methylation of cysteines (+57.02146 Da) as fixed modification, oxidation (+15.99492 Da) of methionine as variable modification and up to two missed trypsin cleavages. In addition, the iTRAQ modifications and deamidation of aspergine/glutamine (0.98402 Da) were used as additional search parameter for the iTRAQ data.

Only peptides with up to q-value of 0.01 (Percolator) (Spivak et al., 2009), Mascot rank 1 were considered for further analysis for the iTRAQ data. For the released peptide data, the identification parameters are indicated in the text. Before data analysis, all identified peptides were reanalyzed using the UniProt database, restricted to the *Solanum tuberosum* taxonomy, to obtain the latest protein annotations. The UniProt annotations for potato proteins were often rudimentary, and it was necessary to rely on the localization of Arabidopsis homologues as given in the UniProt database. In addition, the protein sequence was analyzed by the MULocDeep localization prediction tool (https://mu-loc.org) to obtain further information about localization (Jiang et al. 2021, 2023).

Membrane topology of complex I subunits is based on Maldonado et al. (2020), Maldonado et al. (2023) and Klusch et al. (2023); complex II subunits - based on Huang et al. (2019), Schikowsky et al. (2017) and UniProt; complex III subunits - based on Maldonado et al. (2021), Klusch et al. (2023) and UniProt; complex IV subunits - based on the similarity to human, *Saccharomyces cerevisiae* and *Arabidopsis thaliana* proteins (UniProt), and Maldonado et al. (2021); complex V subunits - based on Gu et al. (2019) and UniProt.

### Statistical treatment of iTRAQ data

The data set consists of quantitative peptide values over the time course (3 time points) for 5 biological replicates. Logarithmic abundances were normalized by the median for each condition in each replicate. Multiple peptide measurements were merged with the RRollup function from the DanteR package (Taverner et al. 2012) allowing for one-hit-wonders and using mean instead of the default median. For each peptide, relative ratios to the average over all conditions were calculated. Relative protein abundances were obtained using the RRollup function with the same parameters as for the peptides.

The generally large number of missing values requires the usage of advanced statistical tools for confident detection of significant changes. We combined a moderated Bayes test (Smyth 2005) and a modified version of rank products (Breitling et al. 2004, Koziol 2010) according to (Schwämmle et al. 2013). Significantly changing proteins versus the control condition (state 4) were obtained using a false discovery rate threshold of 5%, after correction for multiple testing (Storey 2002).

Peptides with ratios that were not consistently changing with protein ratios were identified by carrying out statistical tests on their relative abundance versus protein abundances. Thus, we took each peptide and normalized it by protein abundance consisting of the mean of all peptides except the tested peptide. Further visualization of selected single proteins and the ratios of their peptides was carried out generating heat maps with hierarchical clustering. Therefore, we used the standard heat map function of the R programming language (http://www.R-project.org).

## Limitations of the data

The original data set was obtained by the CID/HCD acquisition method in 2015. MS instrumentation has undergone serious improvements over the last few years, and the quality of our original data does not live up to current minimum requirements. However, the data should be interpreted in the context of the technological limitations of the time, and we think that the quality is sufficient to draw many of the conclusions in this paper. Therefore, we have decided to publish the results, so that others can benefit from this unique dataset.

## Results and Discussion

### Short-term oxidative stress imposed on isolated POM caused protein modifications

We used mitochondria isolated from potato tubers for the experiments as they have little or no alternative oxidase activity and therefore have a weak first line of defence against oxidative stress (Møller 2001). Initially we established conditions under which there was a range of oxidative stress. We incubated mitochondria with a cocktail of substrates (NADH, succinate, malate, and 2-oxoglutarate) to saturate the ETC, we added ADP (state 3), ATP (state 4) or FCCP to modify the reduction level of the ETC and the amount of ROS produced (Møller 2001), and we added the inhibitors antimycin A or KCN to block electron transport in Complex III and IV, respectively, which also increases ROS production (Møller 2001). Finally, we added methyl viologen (the herbicide paraquat), which is very efficient at mediating one-electron transfer from a reduced ETC component to oxygen to give superoxide and other ROS (Vicente et al. 2001). The mitochondria oxidized the substrate cocktail at high rates and showed respiratory control of 2.0 (Fig. 2A). In the presence of FCCP, the rate was slightly higher than state 3 and, as expected, no state 4 was observed (Fig. 2B). Both state 4 and the uncoupled rate was >95% inhibited by KCN, consistent with their lack of alternative oxidase activity (results not shown). In the presence of MV, the rate of oxygen consumption was higher than in state 3 and it was only partially inhibited by KCN (Fig. 2C). H_2_O_2_ was produced during this KCN-insensitive phase as the addition of catalase caused a brief increase in the oxygen concentration (results not shown).

**Figure 2.**
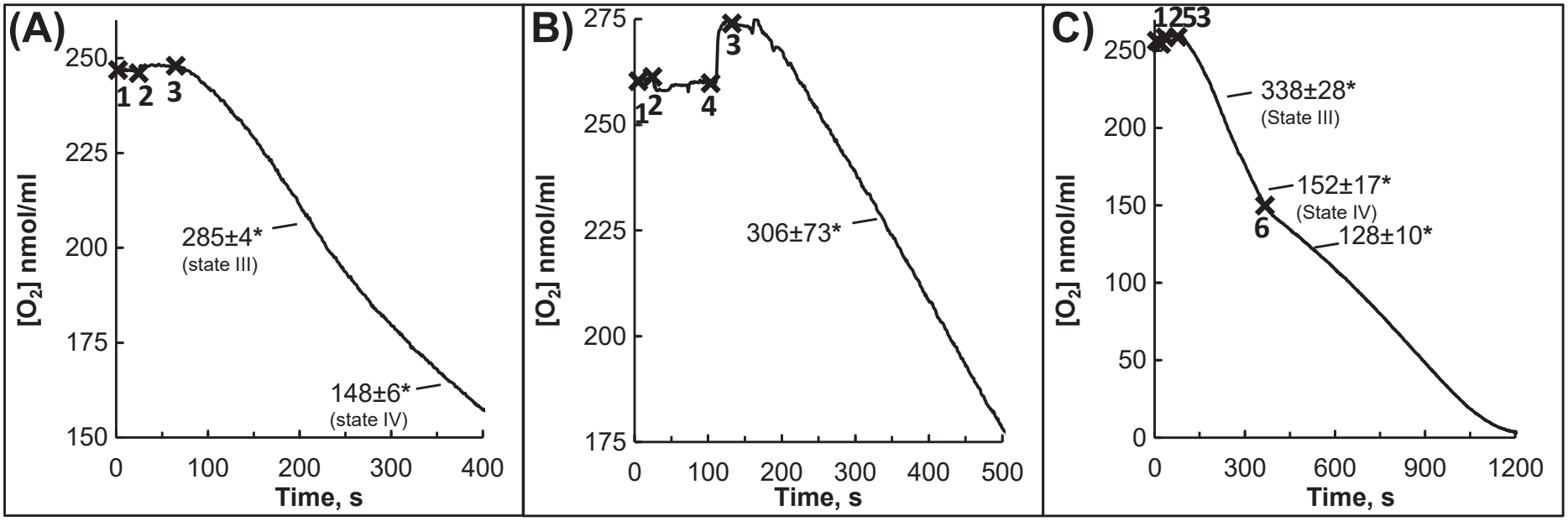
Oxygen consumption by POM under different conditions as affected by alamethicin. Isolated mitochondria (80 µg in 0.8 ml) were incubated in an oxygen electrode under different conditions. a) Control-treatment; b) FCCP treatment; c) MV + KCN-treatment: 1; substrates, 2; co-factors, * respiratory rates in nmol/min/mg. 1, substrates; 2, co-factors; 3, mitochondria; 4, FCCP; 5, MV; 6, KCN.

To quantify the oxidative stress level further, we performed a one-dimensional Western blot to detect carbonylated proteins in POM incubated under the conditions described above. The lowest carbonylation level was observed with FCCP, the highest level with MV and KCN, while state 4 gave an intermediate labelling (Supporting Information Fig. S1). This is consistent with the relative ROS-production rates observed in many studies (Møller 2001, Khan et al. 2024). Based on these results, we chose state 4 (+ATP) as our control treatment, FCCP treatment as low oxidation-level control and MV + KCN as the oxidative stress treatment (all 15 min).

### Many proteins contained modified peptides after oxidative stress treatment

After the 15 min treatment, the mitochondria were pelleted and changes in their proteome quantified by labelling the tryptic peptides with iTRAQ, pooling the samples and analyzing the peptide mixture by LC-MS/MS (Fig. 1). The resulting quantitative data for each peptide was analyzed statistically. We found 69 peptides that did not change in the FCCP treatment but decreased significantly in amount in the MV + KCN treatment relative to the other identified and quantified peptides deriving from the same protein (Table S1).

A decrease in peptide amount relative to the other peptides in that protein indicates that it was modified in such a way that it was no longer identified in the Mascot search. Such a modification could for instance be side-chain oxidation. The vast majority of the peptides (66 out of 69) were the result of trypsin digestion used in the analytical procedure following the incubation (Fig. 1, Table S1). This indicates that the modified peptides were still part of their intact parent protein at the end of the incubation. As an example, a ratio of 0.364 for the FETEENNGVAHFLEHMIFK peptide in Table S1 means that only 36% of the intact parent protein contained the unmodified peptide. It is important to recognize two points: (i) A decrease in peptide amount gives no information about the type of modification, but by choosing peptides that only decreased significantly in the MV + KCN treatment, we are likely to highlight mainly oxidatively modified peptides. (ii) A decreased detection of a peptide does not indicate that the amount of that protein was decreased.

An example of the identification of a protein containing modified peptides is found in Figure 3. We identified a total of 20 peptides belonging to cytochrome c reductase-processing peptidase subunit I (mitochondrial processing peptidase – MPP subunit I), a complex III subunit, giving a coverage of 61%. As required, none of the peptides showed an FCCP/control ratio significantly different from 1.0. By contrast, two of the peptides – FETEENNGVAHFLEHMIFK (ratio 0.364) and VAINELAESVMAFNTNYK (ratio 0.755) – showed a MV+KCN/control ratio significantly below 1.0 (Fig. 3A, highlighted in red on the left; Table S1), indicating that they had been modified. The ratios 0.364 and 0.755 mean that 64% and 24% of the intact parent proteins contained modified forms of the first and second peptide, respectively. The parent protein forms the central part of complex III, contains no transmembrane helices and faces the matrix (Fig. 3B). Together with MPP subunit II it is responsible for removing the presequences from proteins imported across IMM (Maldonado et al. 2021, 2023, Møller et al. 2021).

**Figure 3.**
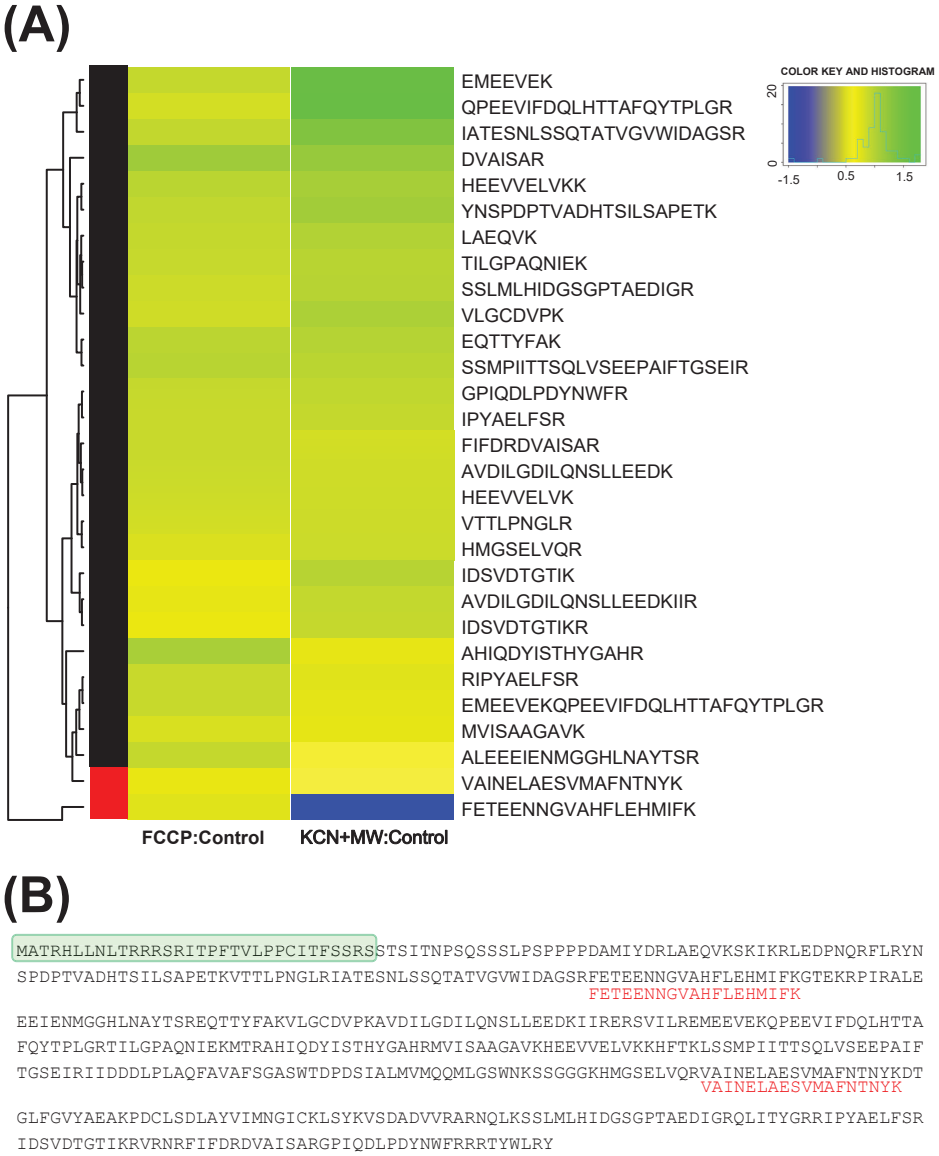
Example of a protein, cytochrome c reductase-processing peptidase subunit I, containing modified peptides after incubation of POM under oxidative stress conditions. A) Heatmap showing all the tryptic peptides identified (sequence coverage: 61%). The clustered heatmap shows the log2 ratios of FCCP:control treatments and KCN+MV:control treatments. The peptide marked with red are significantly different from a ratio of 1 (0 in log2 numbers) in the KCN+MV:control row, but not in the FCCP:control ratio. B) Localization of the two peptides within the protein sequence. In green, a mitochondrial presequence is highlighted; in red, tryptic peptides decreasing significantly in amount. No transmembrane helices were identified. MPP is integrated into complex III and faces the matrix side of the IMM (Maldonado et al., 2021; Maldonando et al., 2023).

The 69 peptides modified during the MV + KCN treatment (Table S1) derived from 66 proteins including all of the respiratory complexes (Complex I – 5, Complex II – 1, Complex III – 3, Complex IV – 3, Complex V – 2), from six out of nine TCA cycle and associated enzymes, from five IMM transporters and from five enzymes involved in ROS turnover (e.g., catalase, superoxide dismutase) as well as from a number of other proteins including OMM proteins (Table S1).

### Many peptides were released from control and oxidatively stressed potato mitochondria

From the first set of experiments, it was clear that after only 15 min of strong oxidative stress many proteins were modified. We therefore tested whether protein degradation occurred during this time by incubating the POM under the same conditions and monitoring the release of peptides into the supernatant. Two pelleting procedures were used. In the control, the POM were pelleted and filtered (to remove all proteins >10 kDa) directly. The peptides appearing in the supernatant would therefore either have been produced outside the IMM or passed through the IMM via the peptide transporter in the IMM (we assume that peptides can pass freely through the OMM) (Young et al. 2001, Møller and Sweetlove 2010). In the second sampling procedure, the mitochondria were incubated for 1 min at the end of the incubation (immediately prior to pelletation) with the pore-forming peptide alamethicin, which makes the IMM permeable to metabolites and peptides both in isolated mitochondria and inside cells (Venard et al. 2003, Johansson et al. 2004, Matic et al. 2005). In the presence of alamethicin, we hoped to find - in addition to the peptides released in the minus-alamethicin controls - peptides produced inside the IMM, but not (yet) released.

A large number of peptides were released from the POM (Fig. 4a), on average 250 for the control (Fig. 4b). Alamethicin more than doubled the total number of peptides appearing in the supernatant (Fig. 4a,b), but there was a high variability in the identity of the peptides as only about 5-10% of the total number were found in two out of three replicates (Fig. 4a). Alamethicin increased the number of peptides in all size classes except those <1000 Da (Fig. 4c). The MV+KCN treatment gave only a small increase in the total number of peptides released, yet the increase was larger for peptides detected in multiple replicates (Fig. 4).

**Fig. 4.**
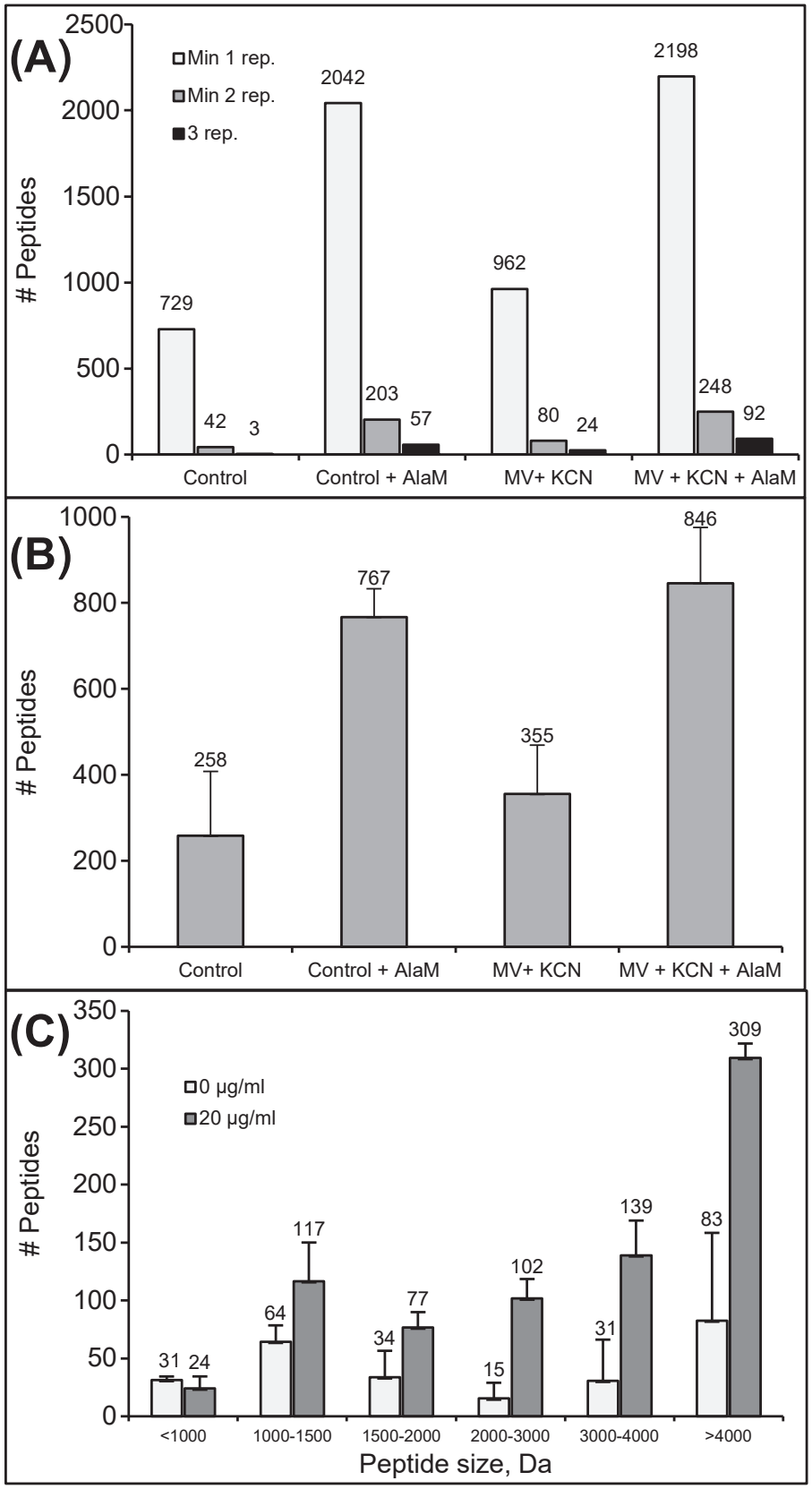
Total number and sizes of peptides released from POM incubated under different conditions as affected by alamethicin. a) The total number of released peptides found in one to three replicates after the treatment under control (state 4), control + AlaM, MV + KCN and MV + KCN + AlaM conditions. b) As a) but with the average number of peptides identified in each replicate. c) Effect of AlaM treatment on the number and size of the released peptides.

When we restricted the data set to include only peptides identified in at least two replicates with a Mascot score of at least 15, in order to get reliable sequence information, we were able to obtain a more definite picture illustrated in the Venn diagrams in Figure 5. All the identified peptides are listed in Table S2 for the four treatment groups and the overlap between them. Table 1 contains only peptides from parent proteins with known mitochondrial localization and function.

**Figure 5.**
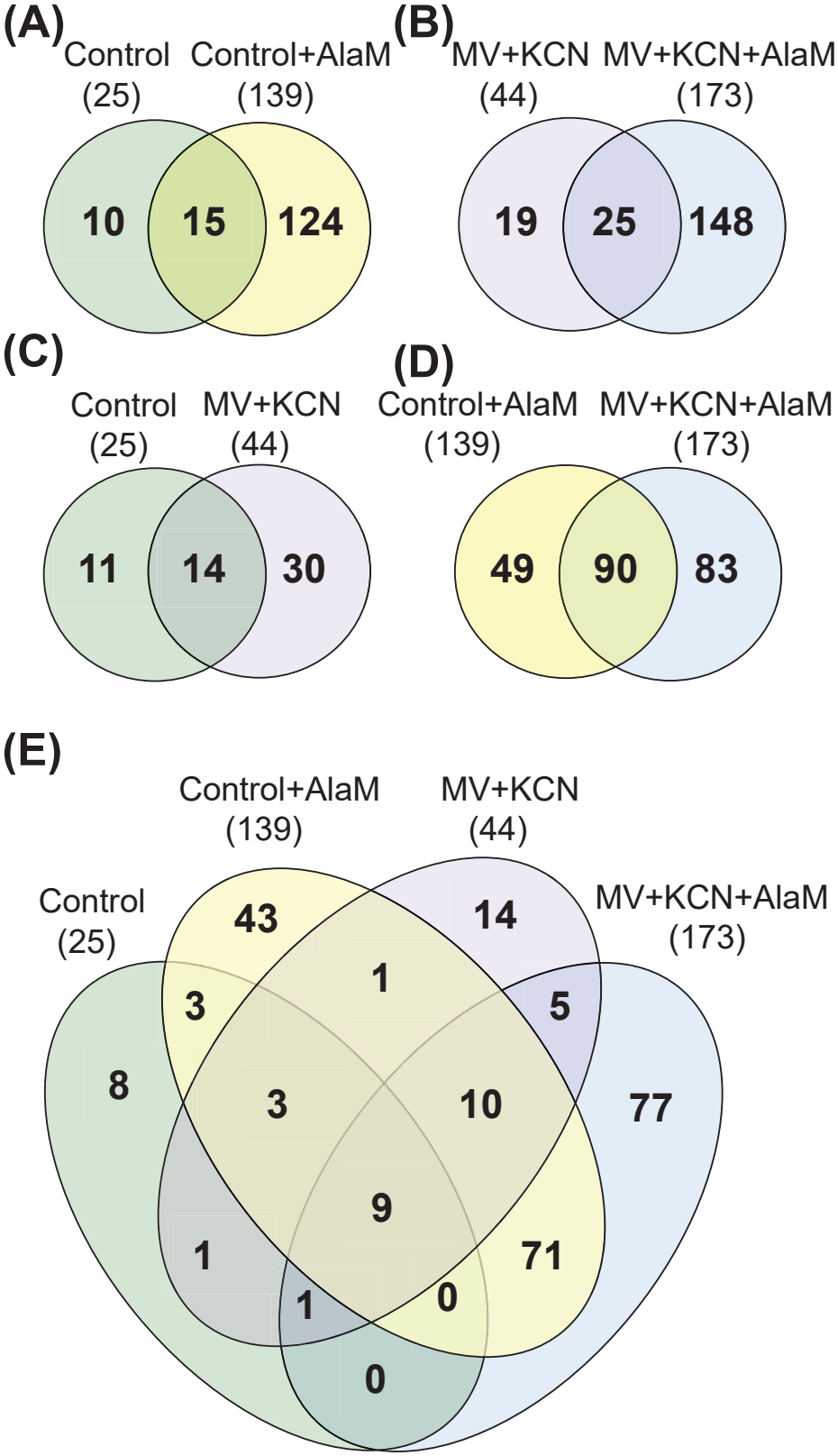
Venn diagrams showing the released and identified peptides from POM incubated under different conditions as affected by alamethicin. The comparisons made are: a) Control and AlaM treatments (giving the effect of alamethicin under control conditions). b) MV+KCN treatment without and with AlaM (giving the effect of alamethicin under oxidative stress conditions). c) Control and MV+KCN treatments (giving the effect of oxidative stress in the absence of alamethicin). d) Control+AlaM and MV+KCN+AlaM treatments (giving the effect of oxidative stress in the presence of alamethicin). e) Control, control+AlaM, MV+KCN and MV+KCN+AlaM treatments (all comparisons at once). In order for a peptide to be considered as identified, it had to be identified in at least two replicates with a Mascot ion score >15. The full list of all the peptides is found in Table S2.

**Table 1.**
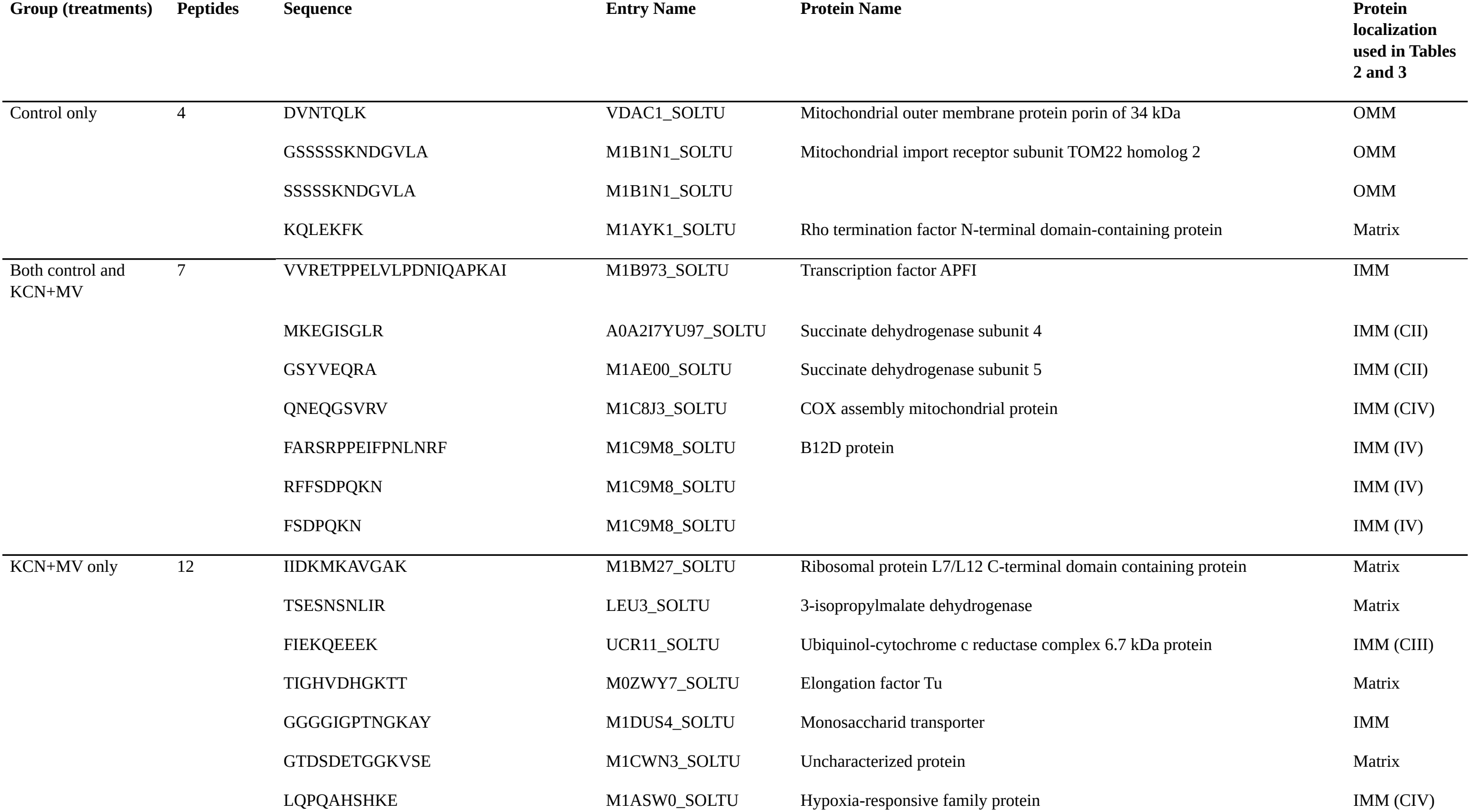
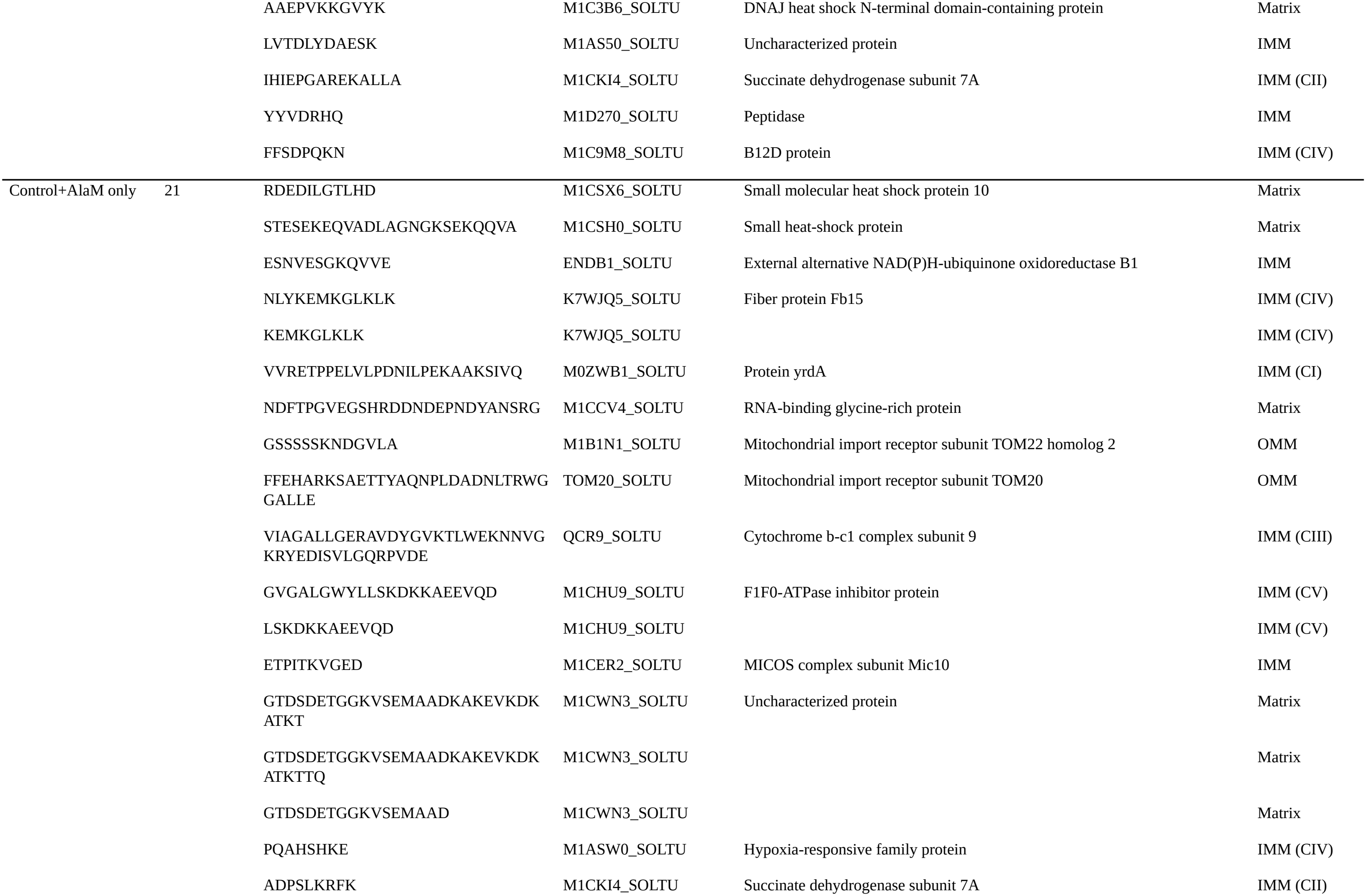
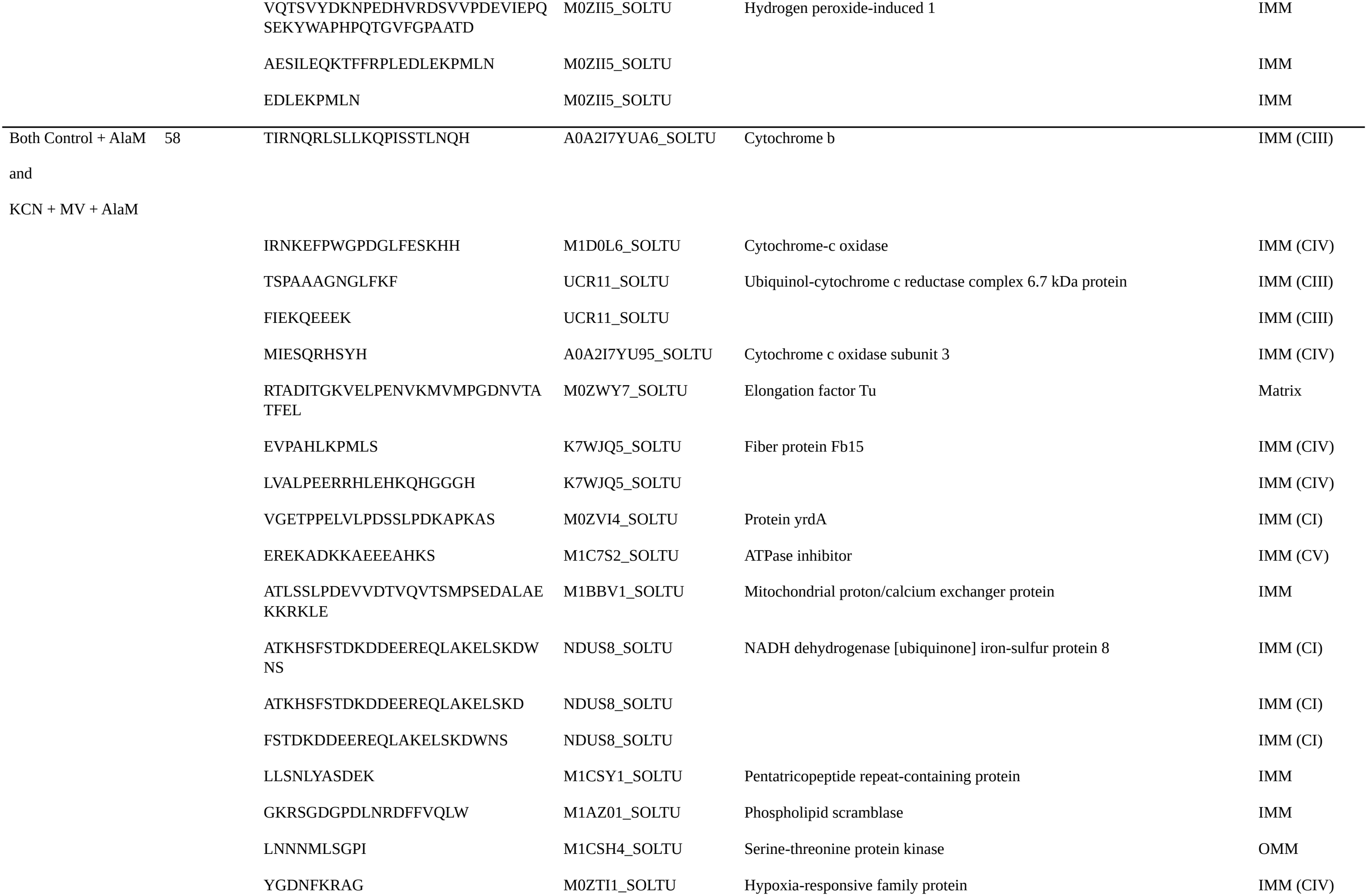
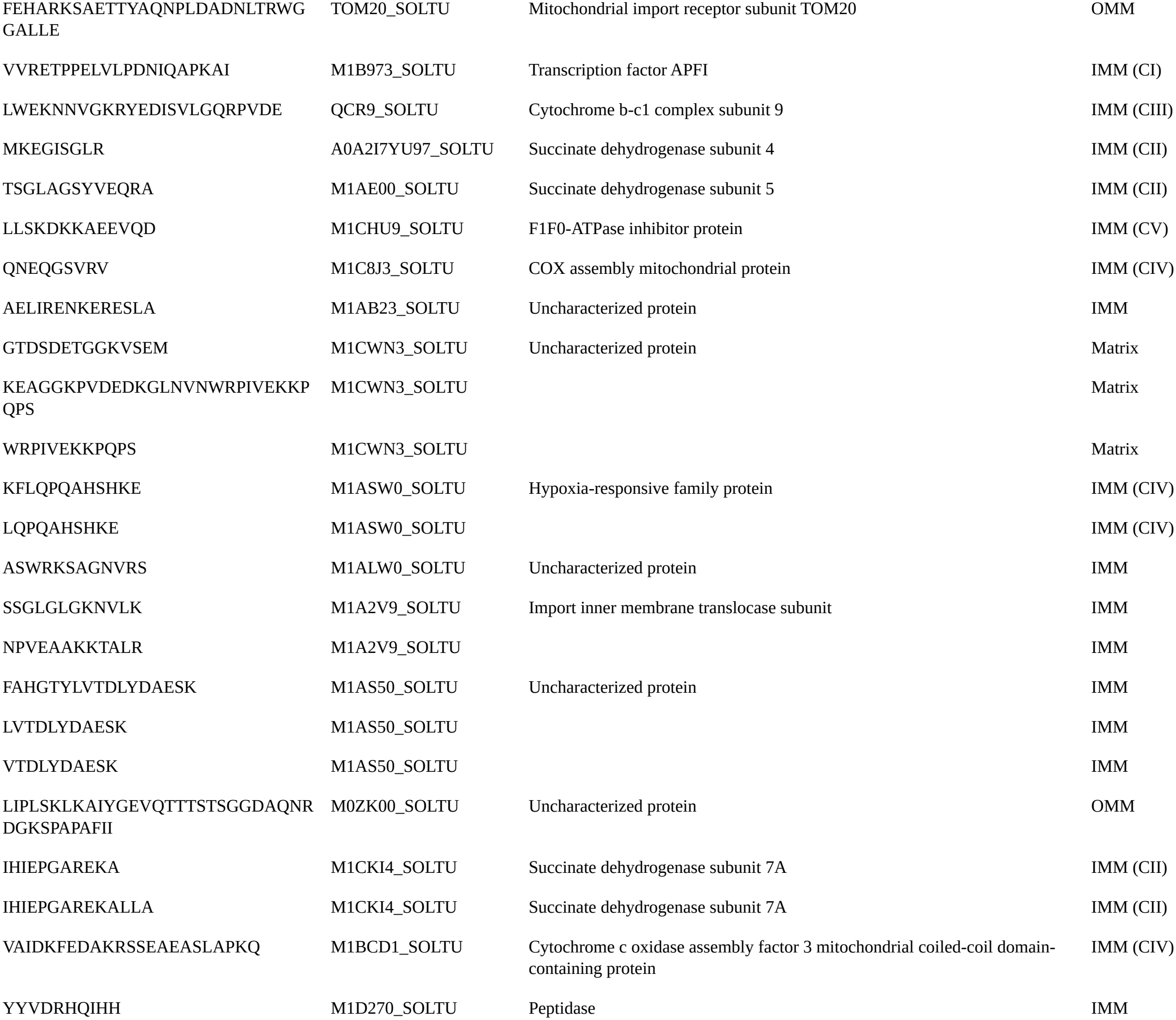
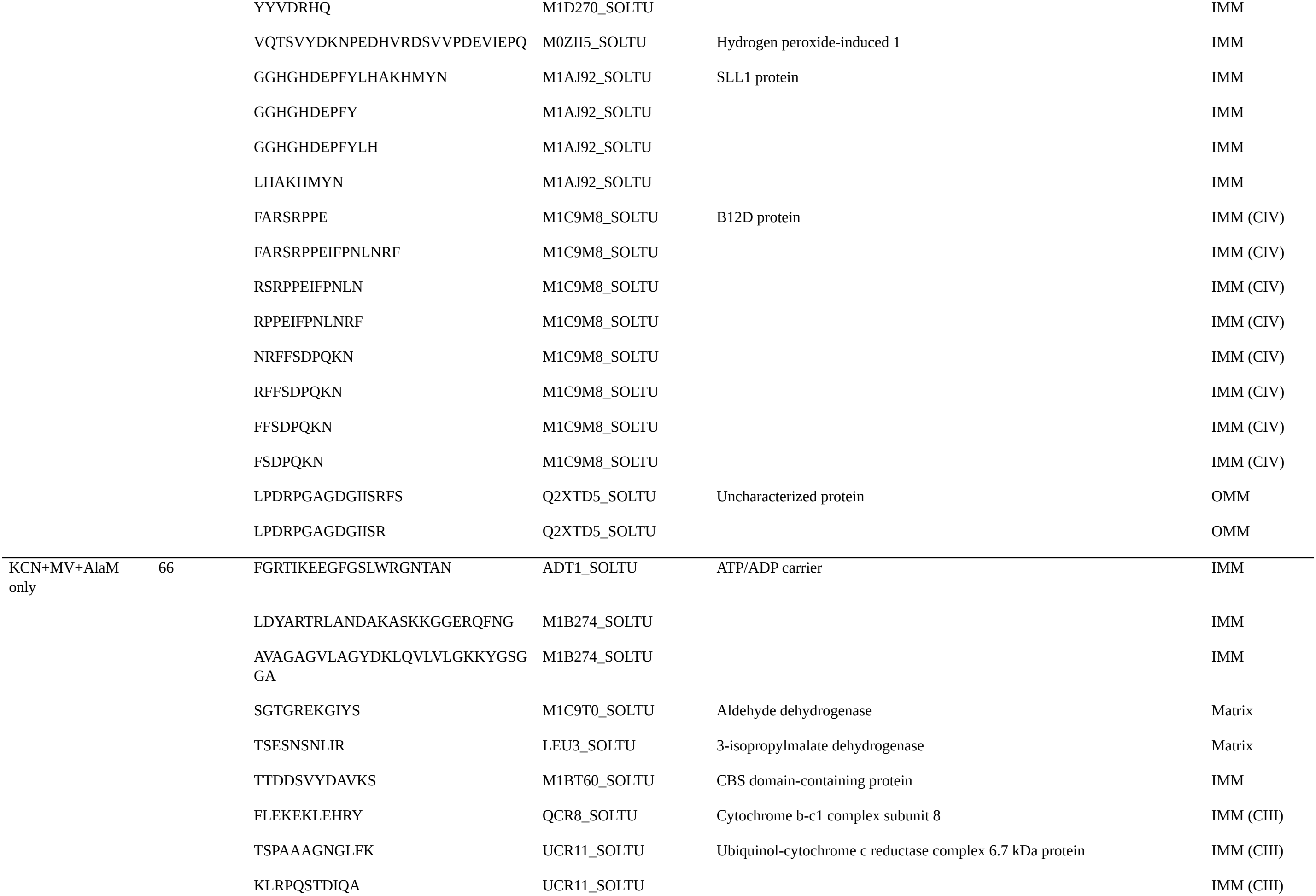
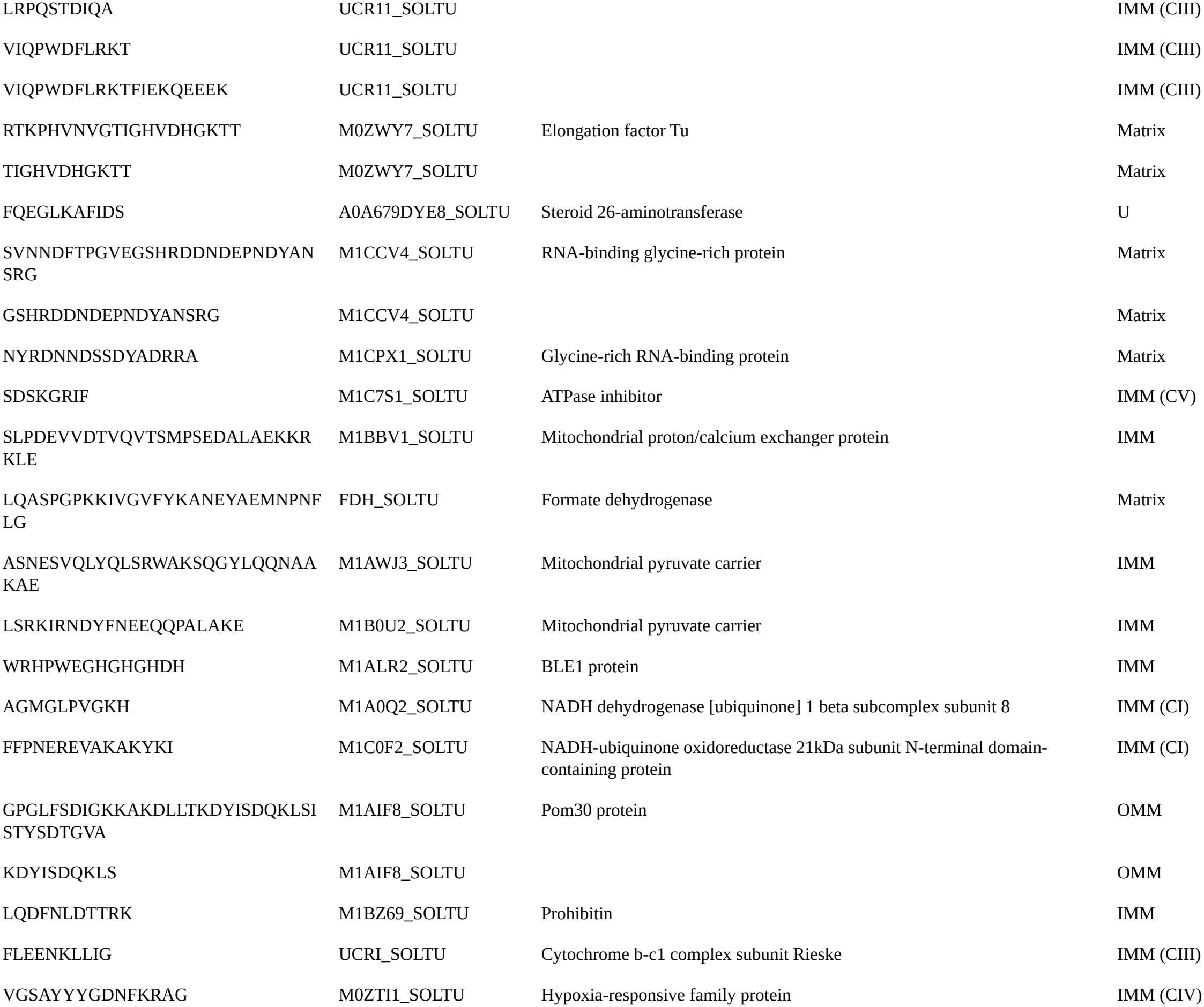
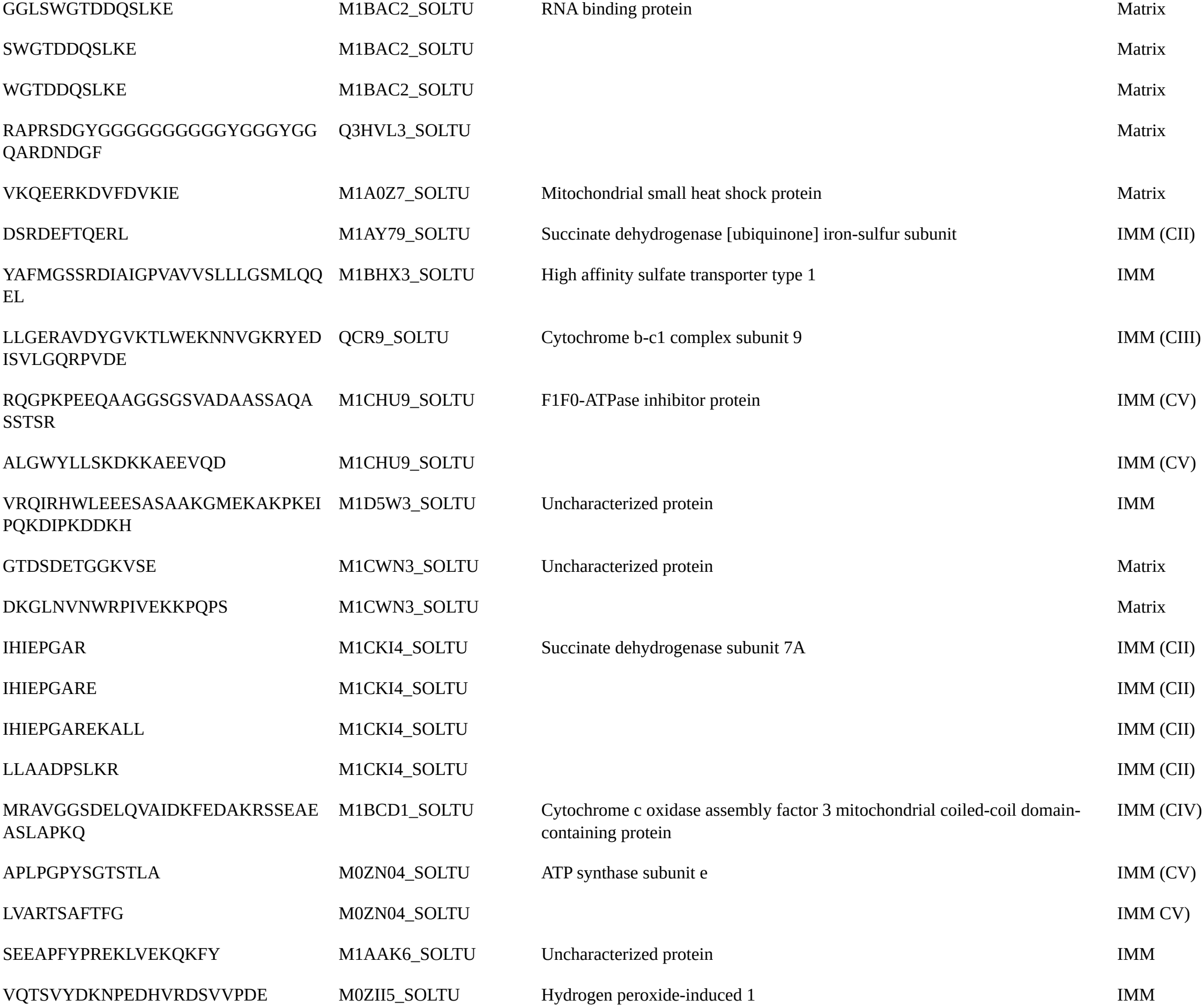
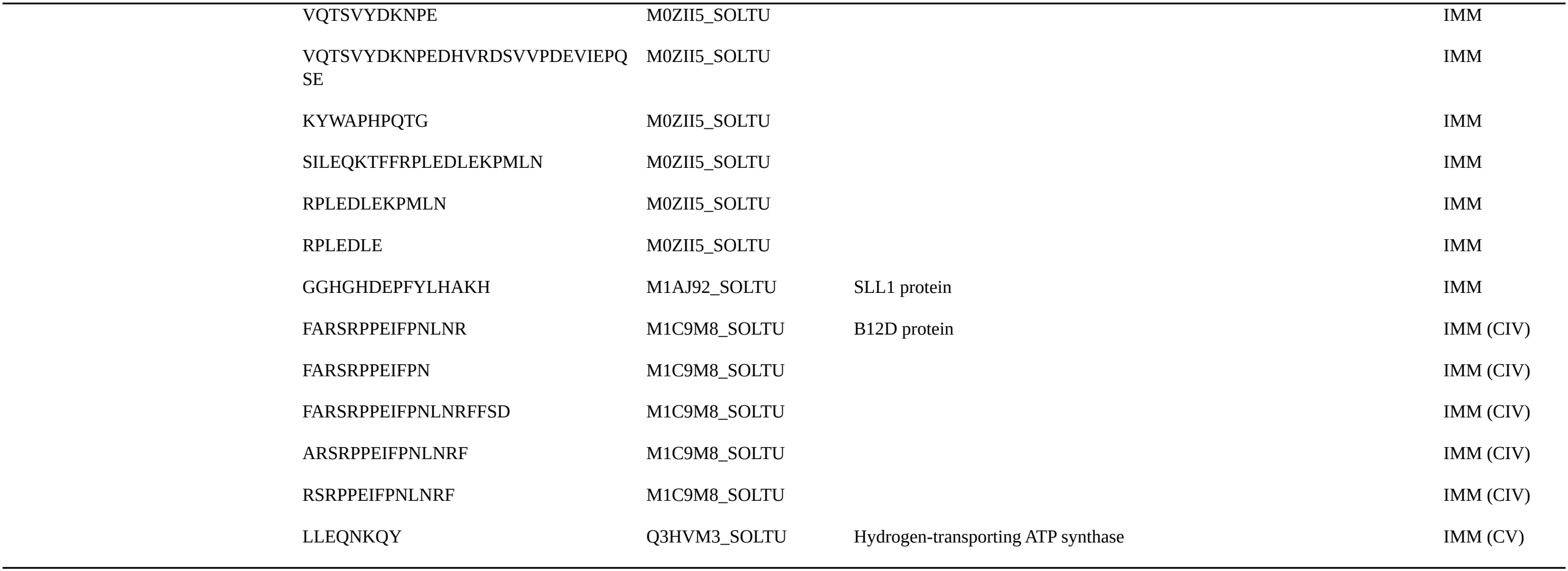
POM peptides released during incubation and deriving from parent proteins with mitochondrial localization and function. The peptides were identified by having a Mascot score of >15 and by being present in two out of three replicates. The “Group (treatment)” refers to the Venn diagrams in Figure 5c and 5d. The list contains only the parent proteins with known mitochondrial localization: IMM, inner mitochondrial membrane; OMM, outer mitochondrial membrane; CI-V after IMM indicates that the protein is part of one of the five OXPHOS complexes. Table S1 in Supporting Information contains the full list of released peptides including those labelled ‘U’ deriving from unknown, uncharacterized or extramitochondrial parent proteins.

| **Group (treatments)** | **Peptides** | **Sequence** | **Entry Name** | **Protein Name** | **Protein localization used in Tables 2 and 3** |
|---|---|---|---|---|---|
| Control only | 4 | DVNTQLK | VDAC1_SOLTU | Mitochondrial outer membrane protein porin of 34 kDa | OMM |
|  |  | GSSSSSKNDGVLA | M1B1N1_SOLTU | Mitochondrial import receptor subunit TOM22 homolog 2 | OMM |
|  |  | SSSSSKNDGVLA | M1B1N1_SOLTU |  | OMM |
|  |  | KQLEKFK | M1AYK1_SOLTU | Rho termination factor N-terminal domain-containing protein | Matrix |
| Both control and KCN+MV | 7 | VVRETPPELVLPDNIQAPKAI | M1B973_SOLTU | Transcription factor APFI | IMM |
|  |  | MKEGISGLR | A0A2I7YU97_SOLTU | Succinate dehydrogenase subunit 4 | IMM (CII) |
|  |  | GSYVEQRA | M1AE00_SOLTU | Succinate dehydrogenase subunit 5 | IMM (CII) |
|  |  | QNEQGSVRV | M1C8J3_SOLTU | COX assembly mitochondrial protein | IMM (CIV) |
|  |  | FARSRPPEIFPNLNRF | M1C9M8_SOLTU | B12D protein | IMM (IV) |
|  |  | RFFSDPQKN | M1C9M8_SOLTU |  | IMM (IV) |
|  |  | FSDPQKN | M1C9M8_SOLTU |  | IMM (IV) |
| KCN+MV only | 12 | IIDKMKAVGAK | M1BM27_SOLTU | Ribosomal protein L7/L12 C-terminal domain containing protein | Matrix |
|  |  | TSESNSNLIR | LEU3_SOLTU | 3-isopropylmalate dehydrogenase | Matrix |
|  |  | FIEKQEEEK | UCR11_SOLTU | Ubiquinol-cytochrome c reductase complex 6.7 kDa protein | IMM (CIII) |
|  |  | TIGHVDHGKTT | M0ZWY7_SOLTU | Elongation factor Tu | Matrix |
|  |  | GGGGIGPTNGKAY | M1DUS4_SOLTU | Monosaccharid transporter | IMM |
|  |  | GTDSDETGGKVSE | M1CWN3_SOLTU | Uncharacterized protein | Matrix |
|  |  | LQPQAHSHKE | M1ASW0_SOLTU | Hypoxia-responsive family protein | IMM (CIV) |
|  |  | AAEPVKKGVYK | M1C3B6_SOLTU | DNAJ heat shock N-terminal domain-containing protein | Matrix |
|  |  | LVTDLYDAESK | M1AS50_SOLTU | Uncharacterized protein | IMM |
|  |  | IHIEPGAREKALLA | M1CKI4_SOLTU | Succinate dehydrogenase subunit 7A | IMM (CII) |
|  |  | YYVDRHQ | M1D270_SOLTU | Peptidase | IMM |
|  |  | FFSDPQKN | M1C9M8_SOLTU | B12D protein | IMM (CIV) |
| Control+AlaM only | 21 | RDEDILGTLHD | M1CSX6_SOLTU | Small molecular heat shock protein 10 | Matrix |
|  |  | STESEKEQVADLAGNGKSEKQQVA | M1CSH0_SOLTU | Small heat-shock protein | Matrix |
|  |  | ESNVESGKQVVE | ENDB1_SOLTU | External alternative NAD(P)H-ubiquinone oxidoreductase B1 | IMM |
|  |  | NLYKEMKGLKLK | K7WJQ5_SOLTU | Fiber protein Fb15 | IMM (CIV) |
|  |  | KEMKGLKLK | K7WJQ5_SOLTU |  | IMM (CIV) |
|  |  | VVRETPPELVLPDNILPEKAAKSIVQ | M0ZWB1_SOLTU | Protein yrdA | IMM (CI) |
|  |  | NDFTPGVEGSHRDDNDEPNDYANSRG | M1CCV4_SOLTU | RNA-binding glycine-rich protein | Matrix |
|  |  | GSSSSSKNDGVLA | M1B1N1_SOLTU | Mitochondrial import receptor subunit TOM22 homolog 2 | OMM |
|  |  | FFEHARKSAETTYAQNPLDADNLTRWGGALLE | TOM20_SOLTU | Mitochondrial import receptor subunit TOM20 | OMM |
|  |  | VIAGALLGERAVDYGVKTLWEKNNVGKRYEDISVLGQRPVDE | QCR9_SOLTU | Cytochrome b-c1 complex subunit 9 | IMM (CIII) |
|  |  | GVGALGWYLLSKDKKAEEVQD | M1CHU9_SOLTU | F1F0-ATPase inhibitor protein | IMM (CV) |
|  |  | LSKDKKAEEVQD | M1CHU9_SOLTU |  | IMM (CV) |
|  |  | ETPITKVGED | M1CER2_SOLTU | MICOS complex subunit Mic10 | IMM |
|  |  | GTDSDETGGKVSEMAADKAKEVKDKATKT | M1CWN3_SOLTU | Uncharacterized protein | Matrix |
|  |  | GTDSDETGGKVSEMAADKAKEVKDKATKTTQ | M1CWN3_SOLTU |  | Matrix |
|  |  | GTDSDETGGKVSEMAAD | M1CWN3_SOLTU |  | Matrix |
|  |  | PQAHSHKE | M1ASW0_SOLTU | Hypoxia-responsive family protein | IMM (CIV) |
|  |  | ADPSLKRFK | M1CKI4_SOLTU | Succinate dehydrogenase subunit 7A | IMM (CII) |
|  |  | VQTSVYDKNPEDHVRDSVVPDEVIEPQSEKYWAPHPQTGVFGPAATD | M0ZII5_SOLTU | Hydrogen peroxide-induced 1 | IMM |
|  |  | AESILEQKTFFRPLEDLEKPMLN | M0ZII5_SOLTU |  | IMM |
|  |  | EDLEKPMLN | M0ZII5_SOLTU |  | IMM |
| Both Control + AlaM<br>and<br>KCN + MV + AlaM | 58 | TIRNQRLSLLKQPISSTLNQH | A0A2I7YUA6_SOLTU | Cytochrome b | IMM (CIII) |
|  |  | IRNKEFPWGPDGLFESKHH | M1D0L6_SOLTU | Cytochrome-c oxidase | IMM (CIV) |
|  |  | TSPAAAGNGLFKF | UCR11_SOLTU | Ubiquinol-cytochrome c reductase complex 6.7 kDa protein | IMM (CIII) |
|  |  | FIEKQEEEK | UCR11_SOLTU |  | IMM (CIII) |
|  |  | MIESQRHSYH | A0A2I7YU95_SOLTU | Cytochrome c oxidase subunit 3 | IMM (CIV) |
|  |  | RTADITGKVELPENVKMVMPGDNVTATFEL | M0ZWY7_SOLTU | Elongation factor Tu | Matrix |
|  |  | EVPAHLKPMLS | K7WJQ5_SOLTU | Fiber protein Fb15 | IMM (CIV) |
|  |  | LVALPEERRHLEHKQHGGGH | K7WJQ5_SOLTU |  | IMM (CIV) |
|  |  | VGETPPELVLPDSSLPDKAPKAS | M0ZVI4_SOLTU | Protein yrdA | IMM (CI) |
|  |  | EREKADKKAEEEAHKS | M1C7S2_SOLTU | ATPase inhibitor | IMM (CV) |
|  |  | ATLSSLPDEVVDTVQVTSMPSEDALAEKKRKLE | M1BBV1_SOLTU | Mitochondrial proton/calcium exchanger protein | IMM |
|  |  | ATKHSFSTDKDDEEREQLAKELSKDWNS | NDUS8_SOLTU | NADH dehydrogenase [ubiquinone] iron-sulfur protein 8 | IMM (CI) |
|  |  | ATKHSFSTDKDDEEREQLAKELSKD | NDUS8_SOLTU |  | IMM (CI) |
|  |  | FSTDKDDEEREQLAKELSKDWNS | NDUS8_SOLTU |  | IMM (CI) |
|  |  | LLSNLYASDEK | M1CSY1_SOLTU | Pentatricopeptide repeat-containing protein | IMM |
|  |  | GKRSGDGPDLNRDFFVQLW | M1AZ01_SOLTU | Phospholipid scramblase | IMM |
|  |  | LNNNMLSGPI | M1CSH4_SOLTU | Serine-threonine protein kinase | OMM |
|  |  | YGDNFKRAG | M0ZTI1_SOLTU | Hypoxia-responsive family protein | IMM (CIV) |
|  |  | FEHARKSAETTYAQNPLDADNLTRWGGALLE | TOM20_SOLTU | Mitochondrial import receptor subunit TOM20 | OMM |
|  |  | VVRETPPELVLPDNIQAPKAI | M1B973_SOLTU | Transcription factor APFI | IMM (CI) |
|  |  | LWEKNNVGKRYEDISVLGQRPVDE | QCR9_SOLTU | Cytochrome b-c1 complex subunit 9 | IMM (CIII) |
|  |  | MKEGISGLR | A0A2I7YU97_SOLTU | Succinate dehydrogenase subunit 4 | IMM (CII) |
|  |  | TSGLAGSYVEQRA | M1AE00_SOLTU | Succinate dehydrogenase subunit 5 | IMM (CII) |
|  |  | LLSKDKKAEEVQD | M1CHU9_SOLTU | F1F0-ATPase inhibitor protein | IMM (CV) |
|  |  | QNEQGSVRV | M1C8J3_SOLTU | COX assembly mitochondrial protein | IMM (CIV) |
|  |  | AELIRENKERESLA | M1AB23_SOLTU | Uncharacterized protein | IMM |
|  |  | GTDSDETGGKVSEM | M1CWN3_SOLTU | Uncharacterized protein | Matrix |
|  |  | KEAGGKPVDEDKGLNVNWRPIVEKKPQPS | M1CWN3_SOLTU |  | Matrix |
|  |  | WRPIVEKKPQPS | M1CWN3_SOLTU |  | Matrix |
|  |  | KFLQPQAHSHKE | M1ASW0_SOLTU | Hypoxia-responsive family protein | IMM (CIV) |
|  |  | LQPQAHSHKE | M1ASW0_SOLTU |  | IMM (CIV) |
|  |  | ASWRKSAGNVRS | M1ALW0_SOLTU | Uncharacterized protein | IMM |
|  |  | SSGLGLGKNVLK | M1A2V9_SOLTU | Import inner membrane translocase subunit | IMM |
|  |  | NPVEAAKKTALR | M1A2V9_SOLTU |  | IMM |
|  |  | FAHGTYLVTDLYDAESK | M1AS50_SOLTU | Uncharacterized protein | IMM |
|  |  | LVTDLYDAESK | M1AS50_SOLTU |  | IMM |
|  |  | VTDLYDAESK | M1AS50_SOLTU |  | IMM |
|  |  | LIPLSKLKAIYGEVQTTTSTSGGDAQNRDGKSPAPAFII | M0ZK00_SOLTU | Uncharacterized protein | OMM |
|  |  | IHIEPGAREKA | M1CKI4_SOLTU | Succinate dehydrogenase subunit 7A | IMM (CII) |
|  |  | IHIEPGAREKALLA | M1CKI4_SOLTU | Succinate dehydrogenase subunit 7A | IMM (CII) |
|  |  | VAIDKFEDAKRSSEAEASLAPKQ | M1BCD1_SOLTU | Cytochrome c oxidase assembly factor 3 mitochondrial coiled-coil domain-containing protein | IMM (CIV) |
|  |  | YYVDRHQIHH | M1D270_SOLTU | Peptidase | IMM |
|  |  | YYVDRHQ | M1D270_SOLTU |  | IMM |
|  |  | VQTSVYDKNPEDHVRDSVVPDEVIEPQ | M0ZII5_SOLTU | Hydrogen peroxide-induced 1 | IMM |
|  |  | GGHGHDEPFYLHAKHMYN | M1AJ92_SOLTU | SLL1 protein | IMM |
|  |  | GGHGHDEPFY | M1AJ92_SOLTU |  | IMM |
|  |  | GGHGHDEPFYLH | M1AJ92_SOLTU |  | IMM |
|  |  | LHAKHMYN | M1AJ92_SOLTU |  | IMM |
|  |  | FARSRPPE | M1C9M8_SOLTU | B12D protein | IMM (CIV) |
|  |  | FARSRPPEIFPNLNRF | M1C9M8_SOLTU |  | IMM (CIV) |
|  |  | RSRPPEIFPNLN | M1C9M8_SOLTU |  | IMM (CIV) |
|  |  | RPPEIFPNLNRF | M1C9M8_SOLTU |  | IMM (CIV) |
|  |  | NRFFSDPQKN | M1C9M8_SOLTU |  | IMM (CIV) |
|  |  | RFFSDPQKN | M1C9M8_SOLTU |  | IMM (CIV) |
|  |  | FFSDPQKN | M1C9M8_SOLTU |  | IMM (CIV) |
|  |  | FSDPQKN | M1C9M8_SOLTU |  | IMM (CIV) |
|  |  | LPDRPGAGDGIISRFS | Q2XTD5_SOLTU | Uncharacterized protein | OMM |
|  |  | LPDRPGAGDGIISR | Q2XTD5_SOLTU |  | OMM |
| KCN+MV+AlaM only | 66 | FGRTIKEEGFGSLWRGNTAN | ADT1_SOLTU | ATP/ADP carrier | IMM |
|  |  | LDYARTRLANDAKASKKGGERQFNG | M1B274_SOLTU |  | IMM |
|  |  | AVAGAGVLAGYDKLQVLVLGKKYGSGGA | M1B274_SOLTU |  | IMM |
|  |  | SGTGREKGIYS | M1C9T0_SOLTU | Aldehyde dehydrogenase | Matrix |
|  |  | TSESNSNLIR | LEU3_SOLTU | 3-isopropylmalate dehydrogenase | Matrix |
|  |  | TTDDSVYDAVKS | M1BT60_SOLTU | CBS domain-containing protein | IMM |
|  |  | FLEKEKLEHRY | QCR8_SOLTU | Cytochrome b-c1 complex subunit 8 | IMM (CIII) |
|  |  | TSPAAAGNGLFK | UCR11_SOLTU | Ubiquinol-cytochrome c reductase complex 6.7 kDa protein | IMM (CIII) |
|  |  | KLRPQSTDIQA | UCR11_SOLTU |  | IMM (CIII) |
|  |  | LRPQSTDIQA | UCR11_SOLTU |  | IMM (CIII) |
|  |  | VIQPWDFLRKT | UCR11_SOLTU |  | IMM (CIII) |
|  |  | VIQPWDFLRKTFIEKQEEEK | UCR11_SOLTU |  | IMM (CIII) |
|  |  | RTKPHVNVGTIGHVDHGKTT | M0ZWY7_SOLTU | Elongation factor Tu | Matrix |
|  |  | TIGHVDHGKTT | M0ZWY7_SOLTU |  | Matrix |
|  |  | FQEGLKAFIDS | A0A679DYE8_SOLTU | Steroid 26-aminotransferase | U |
|  |  | SVNNDFTPGVEGSHRDDNDEPNDYANSRG | M1CCV4_SOLTU | RNA-binding glycine-rich protein | Matrix |
|  |  | GSHRDDNDEPNDYANSRG | M1CCV4_SOLTU |  | Matrix |
|  |  | NYRDNNDSSDYADRRA | M1CPX1_SOLTU | Glycine-rich RNA-binding protein | Matrix |
|  |  | SDSKGRIF | M1C7S1_SOLTU | ATPase inhibitor | IMM (CV) |
|  |  | SLPDEVVDTVQVTSMPSEDALAEKKRKLE | M1BBV1_SOLTU | Mitochondrial proton/calcium exchanger protein | IMM |
|  |  | LQASPGPKKIVGVFYKANEYAEMNPNFLG | FDH_SOLTU | Formate dehydrogenase | Matrix |
|  |  | ASNESVQLYQLSRWAKSQGYLQQNAAKAE | M1AWJ3_SOLTU | Mitochondrial pyruvate carrier | IMM |
|  |  | LSRKIRNDYFNEEQQPALAKE | M1B0U2_SOLTU | Mitochondrial pyruvate carrier | IMM |
|  |  | WRHPWEGHGHGHDH | M1ALR2_SOLTU | BLE1 protein | IMM |
|  |  | AGMGLPVGKH | M1A0Q2_SOLTU | NADH dehydrogenase [ubiquinone] 1 beta subcomplex subunit 8 | IMM (CI) |
|  |  | FFPNEREVAKAKYKI | M1C0F2_SOLTU | NADH-ubiquinone oxidoreductase 21kDa subunit N-terminal domain-containing protein | IMM (CI) |
|  |  | GPGLFSDIGKKAKDLLTKDYISDQKLSISTYSDTGVA | M1AIF8_SOLTU | Pom30 protein | OMM |
|  |  | KDYISDQKLS | M1AIF8_SOLTU |  | OMM |
|  |  | LQDFNLDTTRK | M1BZ69_SOLTU | Prohibitin | IMM |
|  |  | FLEENKLLIG | UCRI_SOLTU | Cytochrome b-c1 complex subunit Rieske | IMM (CIII) |
|  |  | VGSAYYYGDNFKRAG | M0ZTI1_SOLTU | Hypoxia-responsive family protein | IMM (CIV) |
|  |  | GGLSWGTDDQSLKE | M1BAC2_SOLTU | RNA binding protein | Matrix |
|  |  | SWGTDDQSLKE | M1BAC2_SOLTU |  | Matrix |
|  |  | WGTDDQSLKE | M1BAC2_SOLTU |  | Matrix |
|  |  | RAPRSDGYGGGGGGGGGGYGGGYGGQARDNDGF | Q3HVL3_SOLTU |  | Matrix |
|  |  | VKQEERKDVFDVKIE | M1A0Z7_SOLTU | Mitochondrial small heat shock protein | Matrix |
|  |  | DSRDEFTQERL | M1AY79_SOLTU | Succinate dehydrogenase [ubiquinone] iron-sulfur subunit | IMM (CII) |
|  |  | YAFMGSSRDIAIGPVAVVSLLLGSMLQQEL | M1BHX3_SOLTU | High affinity sulfate transporter type 1 | IMM |
|  |  | LLGERAVDYGVKTLWEKNNVGKRYEDISVLGQRPVDE | QCR9_SOLTU | Cytochrome b-c1 complex subunit 9 | IMM (CIII) |
|  |  | RQGPKPEEQAAGGSGSVADAASSAQASSTSR | M1CHU9_SOLTU | F1F0-ATPase inhibitor protein | IMM (CV) |
|  |  | ALGWYLLSKDKKAEEVQD | M1CHU9_SOLTU |  | IMM (CV) |
|  |  | VRQIRHWLEEESASAAKGMEKAKPKEIPQKDIPKDDKH | M1D5W3_SOLTU | Uncharacterized protein | IMM |
|  |  | GTDSDETGGKVSE | M1CWN3_SOLTU | Uncharacterized protein | Matrix |
|  |  | DKGLNVNWRPIVEKKPQPS | M1CWN3_SOLTU |  | Matrix |
|  |  | IHIEPGAR | M1CKI4_SOLTU | Succinate dehydrogenase subunit 7A | IMM (CII) |
|  |  | IHIEPGARE | M1CKI4_SOLTU |  | IMM (CII) |
|  |  | IHIEPGAREKALL | M1CKI4_SOLTU |  | IMM (CII) |
|  |  | LLAADPSLKR | M1CKI4_SOLTU |  | IMM (CII) |
|  |  | MRAVGGSDELQVAIDKFEDAKRSSEAEASLAPKQ | M1BCD1_SOLTU | Cytochrome c oxidase assembly factor 3 mitochondrial coiled-coil domain-containing protein | IMM (CIV) |
|  |  | APLPGPYSGTSTLA | M0ZN04_SOLTU | ATP synthase subunit e | IMM (CV) |
|  |  | LVARTSAFTFG | M0ZN04_SOLTU |  | IMM CV) |
|  |  | SEEAPFYPREKLVEKQKFY | M1AAK6_SOLTU | Uncharacterized protein | IMM |
|  |  | VQTSVYDKNPEDHVRDSVVPDE | M0ZII5_SOLTU | Hydrogen peroxide-induced 1 | IMM |
|  |  | VQTSVYDKNPE | M0ZII5_SOLTU |  | IMM |
|  |  | VQTSVYDKNPEDHVRDSVVPDEVIEPQSE | M0ZII5_SOLTU |  | IMM |
|  |  | KYWAPHPQTG | M0ZII5_SOLTU |  | IMM |
|  |  | SILEQKTFFRPLEDLEKPMLN | M0ZII5_SOLTU |  | IMM |
|  |  | RPLEDLEKPMLN | M0ZII5_SOLTU |  | IMM |
|  |  | RPLEDLE | M0ZII5_SOLTU |  | IMM |
|  |  | GGHGHDEPFYLHAKH | M1AJ92_SOLTU | SLL1 protein | IMM |
|  |  | FARSRPPEIFPNLNR | M1C9M8_SOLTU | B12D protein | IMM (CIV) |
|  |  | FARSRPPEIFPN | M1C9M8_SOLTU |  | IMM (CIV) |
|  |  | FARSRPPEIFPNLNRFFSD | M1C9M8_SOLTU |  | IMM (CIV) |
|  |  | ARSRPPEIFPNLNRF | M1C9M8_SOLTU |  | IMM (CIV) |
|  |  | RSRPPEIFPNLNRF | M1C9M8_SOLTU |  | IMM (CIV) |
|  |  | LLEQNKQY | Q3HVM3_SOLTU | Hydrogen-transporting ATP synthase | IMM (CV) |

Although MV+KCN treatment increased the number of positively identified peptides from 25 in the control to 44 in the treatment (Fig. 5a,b), the overlap between the two treatments was only 14 peptides, while 11 peptides were unique to the control and 30 peptides were unique to the MV+KCN treatment (Fig. 5c). A similar picture emerged for the data obtained with alamethicin (+Ala) – the MV+KCN treatment increased the number of positively identified peptides from 139 in the control to 173 (Fig. 5a,b), but the overlap between the two treatments was only about half (90 peptides), while 49 peptides were unique to the control and 83 peptides were unique to the MV+KCN treatment (Fig. 5d). There was apparently quite an active protein turnover and release of peptides even in the control mitochondria (incubated under state 4 conditions), and the greatly increased ROS production in the MV+KCN treatment appeared to reach different sub-sets of proteins.

### The released peptides identified outside the mitochondria were initially released into the matrix, IMM, IMS or cytosol/medium by ATP-dependent and ATP-independent proteases

Plant mitochondria contain a number of ATP-dependent and ATP-independent proteases involved in protein degradation and/or protein processing (Janska et al. 2010, Kwasniak et al. 2012, Heidorn-Czarna et al. 2022). ATP-dependent proteases – LON, CLP and the FTSH proteases, i-AAA and m-AAA – would have been active under our experimental conditions because ATP was present both in the control incubations (state 4) and in the oxidative stress incubations (state 4 + KCN + MV). The LON and CLP protease complexes are located in the matrix, while the FTSH proteases are IMM complexes where the active site of the *m*-AAA proteases faces the matrix, while the active site of the *i*-AAA faces the IMS.

In Table 1 and Table S2, the parent protein and its subcellular localization are given for all the released peptides. About half of the released peptides derived from known proteins located in the matrix, IMM or OMM, but mainly in IMM (Table 2). The number of peptides released from proteins located in the matrix or IMM increased markedly under oxidative stress conditions, while oxidative stress conditions did not affect the number of peptides deriving from the OMM or the group of proteins with unknown or extramitochondrial localization (Table 2 and Table S2). We identified peptides released from subunits of all the five OXPHOS complexes under control conditions in the presence of alamethicin and many more under oxidative stress conditions (Table 2).

**Table 2.** Localization of parent proteins for peptides released from POM as affected by treatment and alamethicin. Data from Table 1 and Table S2. IMM, inner mitochondrial membrane includes components of the OXPHOS complexes (see also Table 3).

| Protein location | Total peptides – no AlaM |  | Total peptides + AlaM |  | Total peptides |  |
|  | Control | MV+KCN | Control | MV+KCN | No AlaM | +AlaM |
|---|---|---|---|---|---|---|
| OMM | 3 | 0 | 7 | 7 | 3 | 14 |
| IMM | 7 | 14 | 62 | 96 | 21 | 158 |
| Matrix | 1 | 5 | 10 | 20 | 6 | 30 |
| Unknown<br>or<br>Uncharacterized<br>or<br>Extramitochondrial | 14 | 25 | 60 | 50 | 39 | 110 |
| Total | 25 | 44 | 139 | 173 | 69 | 312 |

**Table 3.**
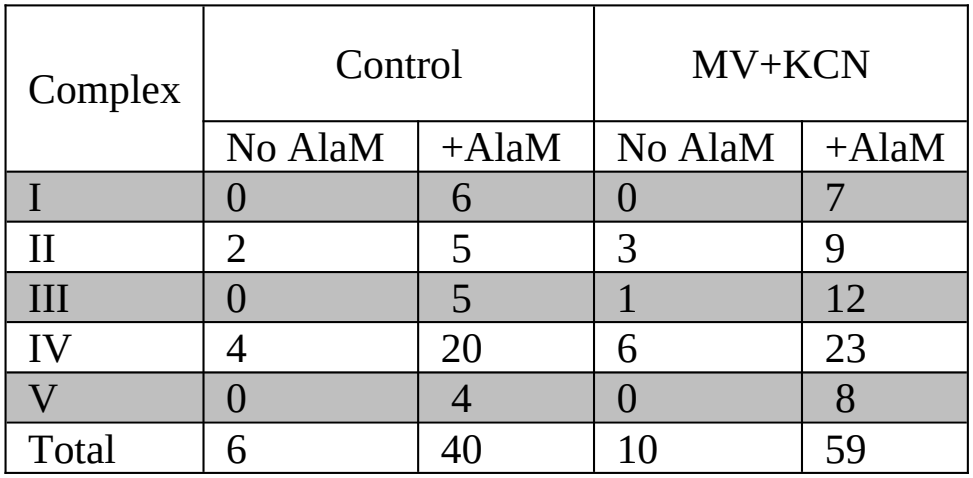
Number of peptides released from the OXPHOS complexes as affected by treatment and alamethicin. Data from Table 2 **and Table S1.**

| Complex | Control |  | MV+KCN |  |
|---|---|---|---|---|
|  | No AlaM | +AlaM | No AlaM | +AlaM |
| I | 0 | 6 | 0 | 7 |
| II | 2 | 5 | 3 | 9 |
| III | 0 | 5 | 1 | 12 |
| IV | 4 | 20 | 6 | 23 |
| V | 0 | 4 | 0 | 8 |
| Total | 6 | 40 | 10 | 59 |

We then carried out a more detailed analysis of the peptides deriving from subunits of the five OXPHOS complexes in the IMM and from subunits of the TOM complex in the OMM. The peptides were aligned with the sequence of the parent protein to identify their localization in relation to the membrane as well as the site of protease action, the so-called degron, defined as five amino acids on the C-terminal side of the cut and five amino acids on the N-terminal side of the same cut. Three examples are shown in Fig. 6.

**Figure 6.**
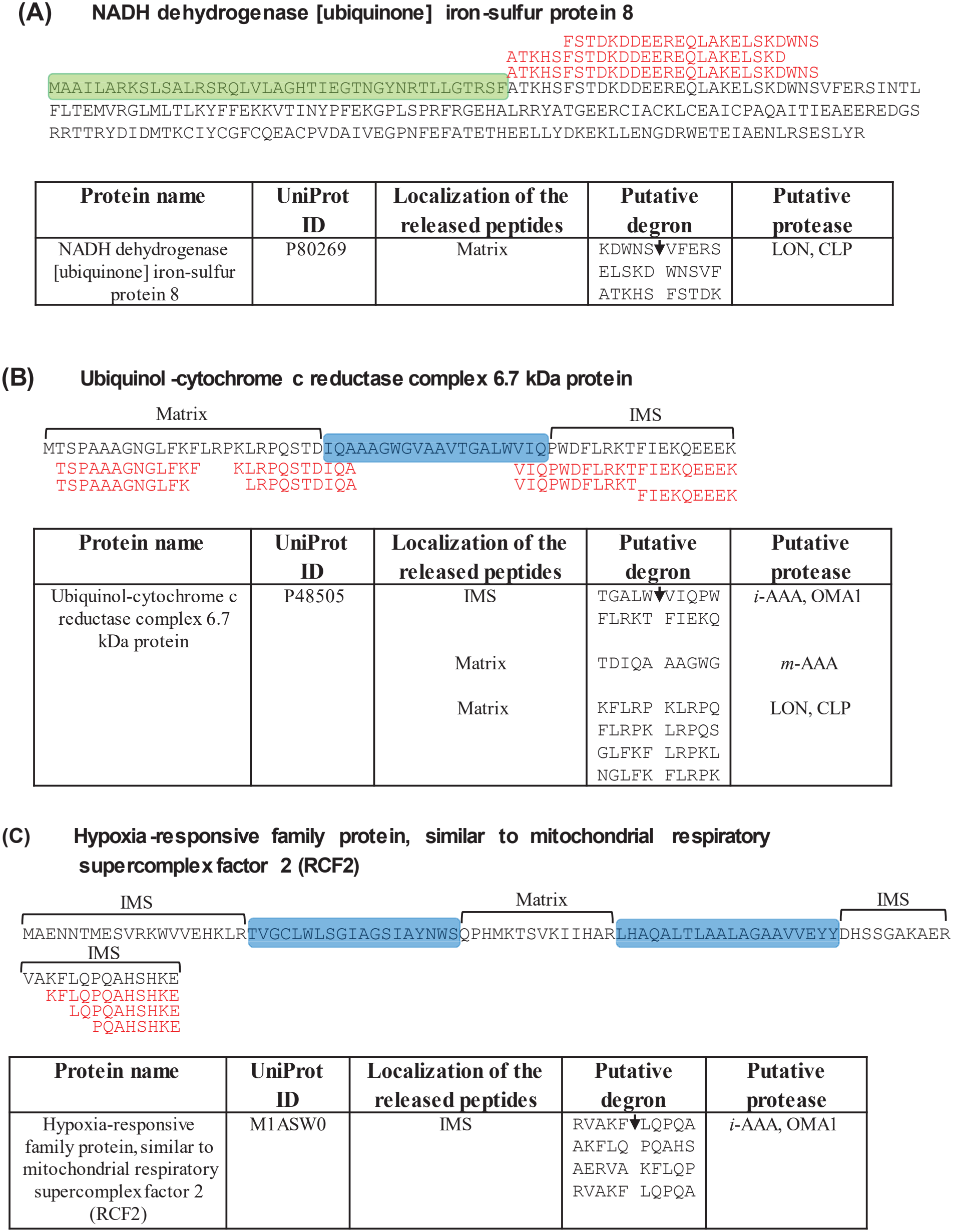
Localization of the released peptides from selected OXPHOS complex subunits within the parent protein sequence, degron sequences and putative proteases involved in cleaving the parent proteins. (A) NADH dehydrogenase [ubiquinone] 1 beta subcomplex subunit 8 (M1A0Q2) (complex I). (B) Ubiquinol-cytochrome c reductase complex 6.7 kDa protein (P48505) (complex III). (C) Hypoxia-responsive family protein, similar to mitochondrial respiratory supercomplex factor 2 (RCF2) (M1ASW0) (complex IV). In green, a mitochondrial presequence is highlighted; in blue, transmembrane domains are depicted; in red, identified peptides derived from a parental protein are presented. Putative degron sequences (degradation signals) are determined as 5 amino acids before and after the putative cleavage site within the identified protein sequence. An arrow indicates a cleavage site. Putative protease involved in the proteolysis of an identified protein: LON, long form radiation-sensitive protease; CLP, caseinolytic protease; *i*-AAA, intermembrane space-AAA protease; OMA1, overlapping with the *m*-AAA protease 1; *m*-AAA, matrix-AAA protease; IMS, intermembrane space.

- Fig. 6A shows the NADH dehydrogenase iron-sulfur protein 8, a homologue of *A. thaliana* TYKY subunit, which is part of the matrix-oriented peripheral arm of Complex I (Klusch et al. 2023, Maldonado et al. 2023). The three released peptides derive from its N-terminal end, and its localization suggests the action of either of the two ATP-dependent matrix-localized proteases LON and CLP (Solheim et al. 2012, Petereit et al. 2020). In Arabidopsis, it is known that the CLP protease targets subunits of complex I (Petereit et al. 2020). On the other hand, the proximity of the subunit to the IMM also suggests that the IMM *m*-AAA protease could be involved in the cleavage. The peptides would initially have been released into the matrix and then made their way through the IMM via alamethicin into the IMS and from there through the OMM porin to be detected in the medium. The three peptides were only detected in the presence of alamethicin (Table 1) consistent with their initial release into the matrix.

- Fig. 6B shows the transmembrane 6.7 kDa subunit of Complex III, from which peptides were released from both sides of the IMM. The only one of the peptides detected in the medium without alamethecin was the C-terminal FIEKQEEEK peptide, which was released into the IMS by the *i*-AAA or OMA1 (Smakowska et al. 2016, Opalinska et al. 2017, Migdal et al. 2017) under oxidative stress (Table 1). This indicates that the other two peptides released from the N-terminal on the outer surface of the IMM could have been anchored in the outer leaflet of the IMM by their N-terminal VIQ tripeptide until released by alamethicin. The peptides released from the matrix-facing N-terminal part of the protein were either the result of LON or CLP action on the N-terminal end, or the result of *m*-AAA action on the transmembrane helix (Kwasniak et. 2012). Interestingly, the degrons identified contain phenylalanine residues, which are putative recognition motifs for *i*-AAA in yeast and mammalian mitochondria (Rampello and Glynn, 2017, Shi et al. 2016), and for the Lon protease in *Escherichia coli* (Gur and Sauer, 2008).

- Fig. 6C shows the hypoxia-responsive protein RCF2, which is part of Complex IV and has two transmembrane helices, so that both the C-terminus and the N-terminus are on the outer IMM surface facing the IMS (Strogolova et al. 2019). The three peptides released were all from the C-terminus and one of them was detected outside the mitochondria in the absence of alamethicin consistent with its location. The IMS localization of the C-terminus and presence of phenylalanine within the recognition motif indicate the action of *i*-AAA, the only ATP-dependent protease active on the IMS side of the IMM (Kwasniak et al. 2012). Involvement of the IMS-facing ATP-independent OMA1 protease should also be considered.

Similar analyses were carried out on all the affected subunits of the five OXPHOS complexes in the IMM as well as the TOM complex in the OMM and the results are summarized in Table 4 and shown in Figures S2-7. We did not find any released peptides from the complex III subunit that contained modified peptides after the oxidative stress treatment (Fig. 3).

**Table 4.** Localization of peptides released from the identified OXPHOS and TOM complex subunits and putative proteases involved in cleaving the parent proteins. Peptide initially released into: IMS, intermembrane space; IMM, inner mitochondrial membrane. Putative protease, a protease involved in the proteolysis of an identified protein: CLP, caseinolytic protease; *i*-AAA, intermembrane space-AAA protease; *m*-AAA, matrix-AAA protease; LON, long form radiation-sensitive protease; OMA1, overlapping with the *m*-AAA protease 1; RBL, rhomboid protease; TOM, translocase of the outer membrane; UPS, the ubiquitin-proteasome system. Based on the sequence analyses presented in Figure 6 and in Supporting Information Figures S2-S7. The protein sequences are presented in Table S2.

| **Protein name** | **Localization of the released peptides** | **Putative protease** |
|---|---|---|
| **Complex I** |  |  |
| NADH dehydrogenase [ubiquinone] 1 beta subcomplex subunit 8 | IMS | i-AAA, OMA1 |
| NADH-Ubiquinone oxidoreductase 21kDa subunit N-terminal domain-containing protein | IMS | i-AAA, OMA1 |
| NADH dehydrogenase [ubiquinone] iron-sulfur protein 8 | matrix | LON, CLP |
| Carbonic anhydrase (Protein yrdA) | matrix | LON, CLP |
| Carbonic anhydrase (Protein yrdA) | matrix | LON, CLP |
| Gamma-carbonic anhydrase (Transcription factor APFI) | matrix | LON, CLP |
| **Complex II** |  |  |
| Succinate dehydrogenase subunit 4, SDH4 | matrix | LON, CLP |
| Succinate dehydrogenase subunit 5, SDH5 | matrix | i-AAA<sup>a</sup>, LON, CLP |
| Succinate dehydrogenase [ubiquinone] iron-sulfur subunit, SDH2 | matrix | i-AAA<sup>b</sup>, LON, CLP |
| Succinate dehydrogenase subunit 7, SDH7 | matrix | LON, CLP |
| **Complex III** |  |  |
| Ubiquinol-cytochrome c reductase complex 6.7 kDa protein | IMS<br>matrix | i-AAA, OMA1<br>m-AAA<br>LON, CLP |
| Cytochrome b-c1 complex subunit 8 | IMS | i-AAA, OMA1 |
| Cytochrome b-c1 complex subunit 9 | IMM, towards IMS | i-AAA, OMA1, RBL<sup>c</sup> |
| Cytochrome b-c1 complex subunit Rieske | IMS | i-AAA, OMA1 |
| **Complex IV** |  |  |
| B12D protein | IMS | i-AAA, OMA1 |
| Cytochrome c oxidase, probable COX6a subunit | IMS | i-AAA, OMA1 |
| Hypoxia-responsive family protein, similar to mitochondrial respiratory supercomplex factor 2 (RCF2) | IMS | i-AAA, OMA1 |
| Hypoxia-responsive family protein, similar to mitochondrial respiratory supercomplex factor 1 (RCF1) | IMM, IMS | i-AAA, OMA1 |
| COX assembly factor 3 mitochondrial coiled-coil domain-containing protein | IMS | i-AAA, OMA1 |
| COX assembly mitochondrial protein, probable cytochrome C oxidase biogenesis factor Cmc1 | IMS | i-AAA, OMA1 |
| **Complex V** |  |  |
| ATP synthase, subunit e | IMM, towards IMS | i-AAA, OMA1, RBL<sup>c</sup> |
| Hydrogen-transporting ATP synthase, subunit g | IMS | i-AAA, OMA1 |
| F1F0-ATPase inhibitor protein | IMS<br>IMM<br>matrix | i-AAA, OMA1<br>m-AAA<br>LON, CLP |
| ATPase inhibitor | matrix | LON, CLP |
| ATPase inhibitor | matrix | LON, CLP |
| **TOM complex** |  |  |
| Mitochondrial import receptor subunit TOM22 homolog 2 | cytosol | UPS, i-AAA<sup>d</sup> |
| Mitochondrial import receptor subunit TOM20 | cytosol | UPS |
| Uncharacterized protein, probable mitochondrial import receptor subunit TOM9 | cytosol | UPS |

<sup>a</sup> In *A. thaliana*, the SDH5 subunit is likely under proteolytic control of the *i*-AAA protease FTSH4 (Opalinska et al., 2017); <sup>b</sup> In *A. thaliana*, FTSH4 protease is required for the degradation of a seed-specific SDH2 paralogue SDH2-3 (Heidorn-Czarna et al., 2018); <sup>c</sup> RBL proteases are involved in a regulated intramembrane proteolysis in which a protein substrate is cleaved at its transmembrane region within the lipid bilayer (Kmiec-Wisniewska et al., 2008); <sup>d</sup> In the yeast *S. cerevisiae*, the TOM complex subunit Tom22 is degraded by the *i*-AAA protease Yme1 (Wu et al., 2018).

Peptides from OXPHOS complex subunits initially released into the matrix, but appearing outside the mitochondria in the absence of alamethicin, could have been transported across the IMM into the IMS by the plant analogue of the peptide transporter identified in yeast mitochondria (Haynes et al. 2010, Sweetlove et al. 2010)

In addition to being able to cut proteins protruding into the matrix or into the IMS, both *m*-AAA and *i*-AAA are able to cut transmembrane domains of IMM proteins, and we observed several examples of this: (i) Complex III 6.7 kDa protein (Fig. 6B); (ii) in Complex III subunit 9 (Fig. S4C); (iii) Complex IV RCF1 protein (Fig. S5D); (iv) Complex V F1F0-ATPase inhibitor protein (Fig. S6C). FTSH4 is an *i*-AAA protease that degrades oxidatively damaged mitochondrial proteins (Smakowska et al. 2016, Opalinska et al. 2017), so it could have been the protease specifically responsible for the release of peptides from the IMS side of the OXPHOS complexes. Remarkably, a yeast *i*-AAA protease is able to cleave the outer membrane TOM22 subunit (Wu et al. 2018), and we observed such a cleavage in the plant mitochondrial analogue of TOM22 (Table 4, Fig. S7A).

The ubiquitin-proteasome system UPS is suggested to be the putative protease responsible for the release of peptides from the TOM complex in the OMM (Table 4). UPS is normally considered to be a cytosolic system (Li et al. 2022), but the proteome of Arabidopsis mitochondria contains many proteins belonging to that system (Jiang et al. 2021). It is possible that UPS is attached to the OMM and therefore co-purifies with the mitochondria similar to what has been observed for glycolytic enzymes, cytoskeleton components and cytosolic ribosomes (Møller et al. 2021).

### Protein turnover

In our experiments, the actively respiring mitochondria released about 50% more peptides (more precisely phrased, a 50% higher number of different peptides) when exposed to strong oxidative stress than under our control conditions (Fig. 5, Table 1, Table S2). There was only a 30-50% overlap between the parent proteins for the two conditions (Fig. 5c,d) indicating that the processes differ. It is possible that the peptides released in the control incubations derived from ordinary protein turnover caused at least in part by ROS modifications. There is a constant turnover of the mitochondrial proteome in Arabidopsis cells growing under normal unstressed conditions, where the shortest half-life observed was 31 h (Nelson et al. 2013, Huang et al. 2020, Møller et al. 2021). The increased ROS production under strong oxidative stress caused by KCN + MV was perhaps caused by the appearance of hyper-reduced sites in the electron transport chain due to downstream inhibition of the electron transport chain at complex IV. ROS produced at such new sites would reach other parts of the mitochondrial proteome and could have caused the release of peptides from a different set of proteins.

Many of the peptides from the OXPHOS complexes are predicted to be released initially into the IMS, including peptides deriving from Complex I, III, IV and V, but not from Complex II. This is interesting given that Complexes I, II and III, but not complexes IV and V, generate ROS (Møller 2001, Brand 2010, Belt et al. 2017) under normal conditions. However, as mentioned above, in the presence of KCN and MV, it is likely that other sites for ROS production are active, e.g. in Complex IV. In contrast, Complex V would be unlikely to harbor such a site, because it is not involved in electron transport. However, when Sweetlove et al. (2002) exposed Arabidopsis cell cultures to oxidative stress conditions by adding H_2_O_2_ to the growth medium, the mitochondria contained degradation products of two Complex V subunits. This is consistent with our observation that peptides are released from complex V under oxidative stress conditions.

## Conclusions

Many peptides were released from actively respiring mitochondria both under control conditions and under strong oxidative stress. The peptides were mainly released from their parent proteins by the ATP-dependent proteases located in the matrix and in the IMM. Many of those peptides derived from the OXPHOS complexes in the IMM and some of them are predicted to be released by the proteases directly into the IMS. These peptides are the primary potential retrograde signaling molecules. However, peptides initially released on the inside of the IMM are also potential retrograde signaling molecules as they could be transported across the IMM into the IMS by the plant analogue of the peptide transporter identified in yeast mitochondria (Haynes et al. 2010, Sweetlove et al. 2010). In either case, once the peptides are in the IMS, they can cross the OMM and reach the cytosol and directly or indirectly lead to the cleavage and activation of the ANAC017 transcription factor in the endoplasmic reticulum, allowing its passage into the nucleus where it activates a number of stress-related genes (Ng et al. 2013).

## Acknowledgements

We are grateful for the support of Adelina Rogowska-Wrzesinska and Katarzyna Wojdyla throughout this project. The work was supported by grants from The Swedish Research Council to AGR (2020-485 05417) and OVA (2021-04358), a grant from Carl Trygger Foundation (CTS 22: 1981) to OVA and a grant from the Danish Council for Independent Research - Natural Sciences to IMM.

## Author contributions

JFH, AGR and IMM designed the experiments; JFH did the experimental work; JFH, VS, and MHC did the bioinformatic analyses; and JFH and IMM wrote the manuscript with contributions from MHC, OVA and AGR.

## Data availability statement

The data that support the findings of this study are openly available in Figshare at https://doi.org/10.6084/m9.figshare.28607600.v1.

## Abbreviations

ETC: electron transport chain
IMM: inner mitochondrial membrane
LC-MS: liquid chromatography-mass spectrometry
MV: methyl viologen
OMM: outer mitochondrial membrane
POM: potato tuber mitochondria
ROS: reactive oxygen species

## Supporting Information

Table S1 and S2 – see separate files

Figures S1-S7 – see separate file

