## Supporting information for "Oxidative stress-induced mitochondrial protein degradation and peptide release"

Figures S1-S7

**Figure S1. OxyBlot of POM incubated under different conditions (left) and coomassie stained loading control (right).** Lane 1: Control (state 4), 2: FCCP, 3: antimycin A, 4: MV, 5: antimycin A + MV (15 min), 6: antimycin A + MV (30 min), 7: KCN, 8: KCN + MV (15 min), 9: KCN + MV (30 min). Only the conditions used in lanes 1, 2 and 8 were used in the other experiments.

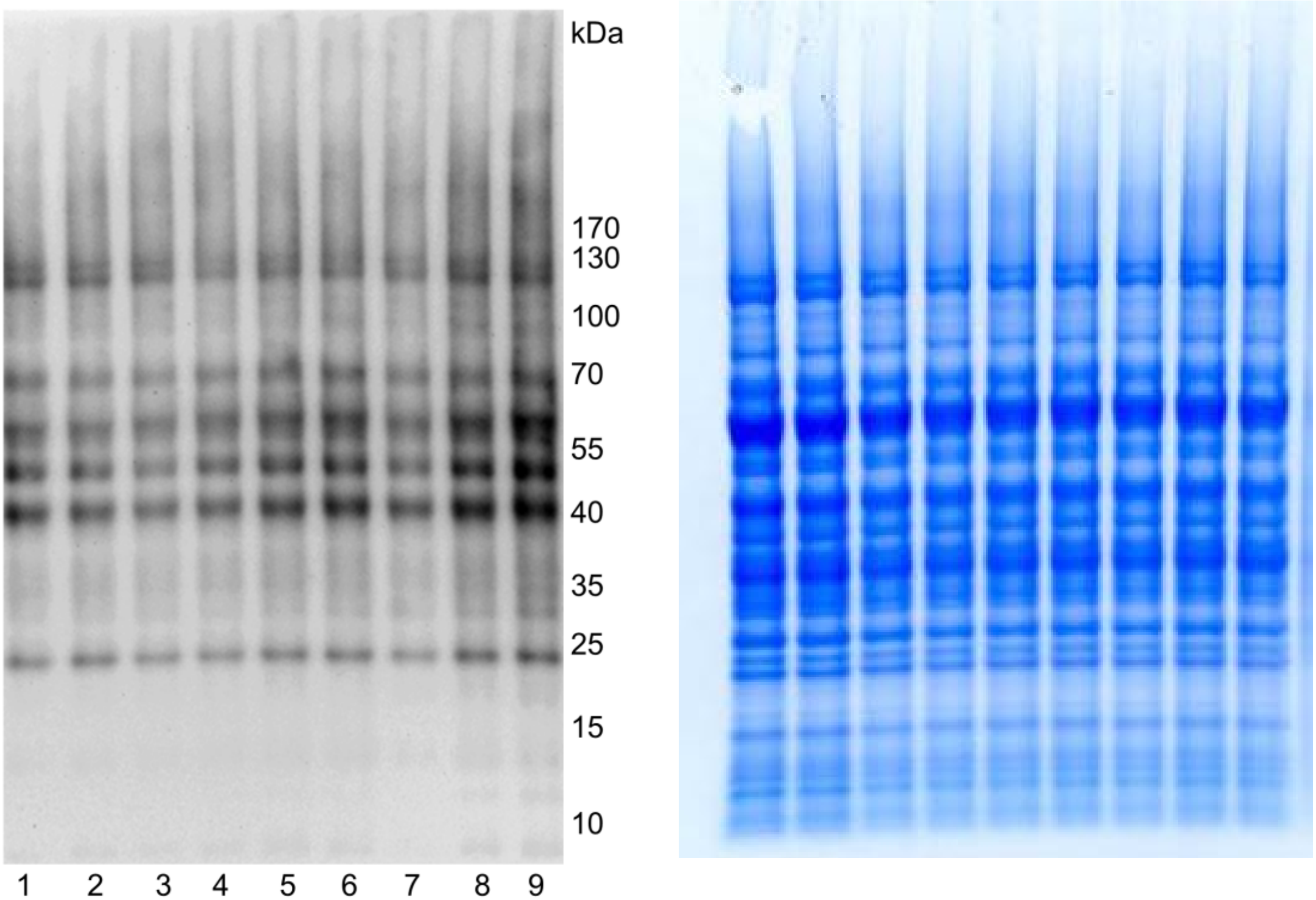

**Figure S2. Localization of the released peptides of the OXPHOS complex I subunits within the parent protein sequence.** **(A)** NADH dehydrogenase [ubiquinone] 1 beta subcomplex subunit 8 (M1A0Q2). **(B)** NADH-ubiquinone oxidoreductase 21kDa subunit N-terminal domain-containing protein (M1C0F2). **(C)** NADH dehydrogenase [ubiquinone] iron-sulfur protein 8 (P80269). **(D)** Carbonic anhydrase (Protein yrdA) (M0ZWB1). **(E)** Carbonic anhydrase (Protein yrdA) (M0ZVI4). **(F)** Gamma-carbonic anhydrase (Transcription factor APFI) (M1B973). In green, a mitochondrial presequence is highlighted; in blue, transmembrane domains are depicted; in red, identified peptides derived from the parent protein are presented. **(G)** Putative degron sequences (degradation signals) determined as 5 amino acids before and 5 amino acids after the putative cleavage site within the identified protein sequence. An arrow indicates the cleavage site.

### A M1A0Q2, NADH dehydrogenase [ubiquinone] 1 beta subcomplex subunit 8

```
                                                    IMS
MAGRLSNVATRIMGGNGVVARSVASSLRTRAGMGLPVGKHIVPDKPLHVNDELTWDNGTPFPEPCIDRIADTVGKYE
                              AGMGLPVGKH
ALAWLCGGLSCFVGIGLLAVWNDKASKIPFVSLHLLNSNSVLSLFV
```

### B M1C0F2, NADH-ubiquinone oxidoreductase 21kDa subunit N-terminal domain-containing protein

```
              IMS                                    Matrix
MNTDITASAKPEYPVVDRNPPFTKTVGNFNTLDYLRLTTITGISVTVGYLSGIKPGIRGPSMVTGGLIGLMGGFMYAY
QNSAGRLMGFFPNEREVAKAKYKI
         FFPNEREVAKAKYKI
           IMS
```

### C P80269, NADH dehydrogenase [ubiquinone] iron-sulfur protein 8

```
                                              FSTDKDDEEREQLAKELSKDWNS
                                         ATKHSFSTDKDDEEREQLAKELSKD
                                         ATKHSFSTDKDDEEREQLAKELSKDWNS
MAAILARKSLSALRSRQLVLAGHTIEGTNGYNRTLLGTRSFATKHSFSTDKDDEEREQLAKELSKDWNSVFERSINTL
FLTEMVRGLMLTLKYFFEKKVTINYPFEKGPLSPRFRGEHALRRYATGEERCIACKLCEAICPAQAITIEAEEREDGS
RRTTRYDIDMTKCIYCGFCQEACPVDAIVEGPNFEFATETHEELLYDKEKLLENGDRWETEIAENLRSESLYR
```

### D M0ZWB1, Carbonic anhydrase (Protein yrdA)

```
MGTLGKAIYSLGSIVRATGKALDRVGNRLQGSSHIEEHLSRHRTLMNIFDKAPVVDKDVFVAPGATVIGDVHVGRNSS
IWYGCVLRGDVNSISVGSGTNIQDNSLVHVAKSNISQKVLPTIIGNNVTVGHSAVVHGCTIEDEAFIGMGATLLDGVH
VEKHAMVAAGSLVKQNTRIPSGEVWAGNPAKFLRKLTDEEIAFIAQSATNYCNLARVHAAENSKSFDEIEFEKMLRKK
YAKRDEEYDSMIGVVRETPPELVLPDNILPEKAAKSIVQ
             VVRETPPELVLPDNILPEKAAKSIVQ
```

### E M0ZVI4, Carbonic anhydrase (Protein yrdA)

```
MGSAMKAIYTVGFWIRETGQALDRLGCRLQGNYYFQEHLSRHRTLMNLFDKVPVVEKDAFVAPSASIIGDVHIGRSAS
IWYGCVLRGDVNSVSIGAGTNVQDNSLIHVAKSNISGKVLPTIIGKNVTIGHSAVLHGCTVEDEAFIGMGATVLDGAV
VEKNAMVAAGAHVRQNTRIPFGEVWGGNPARFLRKLTEEEIAFISESAANYSNLAQVHAAENAKELDKIEFEKVLRKK
LARKDEEYDSMLGVGETPPELVLPDSSLPDKAPKAS
             VGETPPELVLPDSSLPDKAPKAS
```

### F M1B973, Gamma-carbonic anhydrase (Transcription factor APFI)

```
MGTLGKAIYTVGFWIRETGQAIDRLGCRLQGNYYFHEQLSRHRTLMNLFNKAPMVDKDAFVAPSASLIGDVHVGRNAI
WYGCVLRGDVNSISIGAGSNIQDNSLVHVAKSNLSGKVLPTIIGNNVTVGHSAVLHGCTVEDEAFVGMGATLLDGAVV
EKNAMVAAGALVRQNTRIPCGEVWGGNPARFLRKLTQEEIAFISESAANYSNLAQVHAGENAKSFDAIEFEKVLRKKF
ARKDEEYDSMLGVVRETPPELVLPDNIQAPKAI
            VVRETPPELVLPDNIQAPKAI
             VRETPPELVLPDNIQAPKAI
```

**Figure S2. *Continuation.***

**G**

| Protein (UniProt ID) | Putative degron |
| --- | --- |
| M1A0Q2 | PVGKH ↓ IVPDK |
| M1C0F2 | GRLMG FFPNE |
| P80269 | KDWNS VFERS<br>ELSKD WNSVF<br>ATKHS FSTDK |
| M0ZWB1 | DSMIG VVRET |
| M0ZVI4 | DSMLG VGETP |
| M1B973 | SMLGV VRETP<br>DSMLG VVRET |

**Figure S3. Localization of the released peptides of the OXPHOS complex II subunits within the parent protein sequence.** **(A)** Succinate dehydrogenase subunit 4, SDH4 (A0A2I7YU97). **(B)** Succinate dehydrogenase subunit 5, SDH5 (M1AE00). **(C)** Succinate dehydrogenase [ubiquinone] iron-sulfur subunit, SDH2 (M1AY79). In green, a mitochondrial presequence is highlighted; in blue, transmembrane domains are depicted; in red, identified peptides derived from the parent protein are presented. **(D)** Succinate dehydrogenase subunit 7, SDH7 (M1CKI4). **(E)** Putative degron sequences (degradation signals) determined as 5 amino acids before and 5 amino acids after the putative cleavage site within the identified protein sequence. An arrow indicates the cleavage site.

**A** **A0A2I7YU97, Succinate dehydrogenase subunit 4, SDH4**

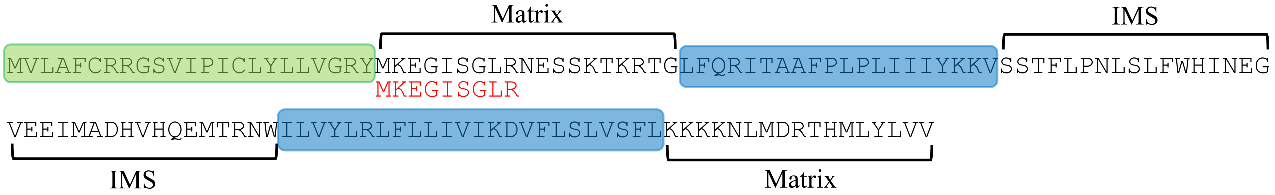



**B** **M1AE00, Succinate dehydrogenase subunit 5, SDH5**

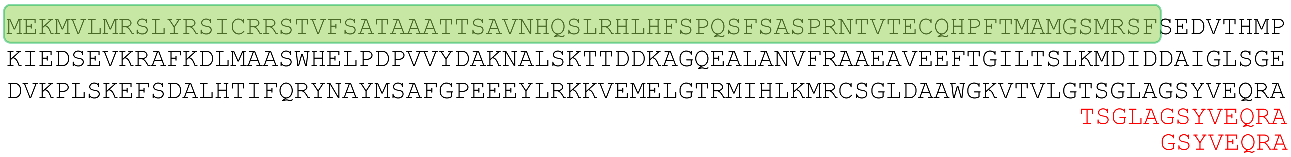



**C** **M1AY79, Succinate dehydrogenase [ubiquinone] iron-sulfur subunit, SDH2**

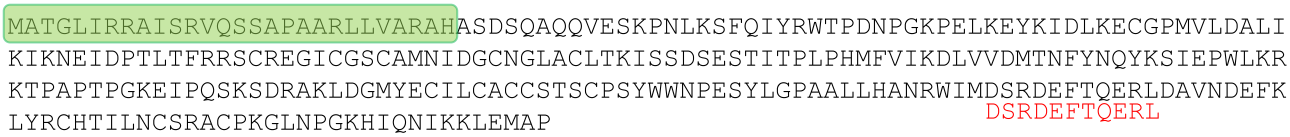



**D** **M1CKI4, Succinate dehydrogenase, subunit 7, SDH7**

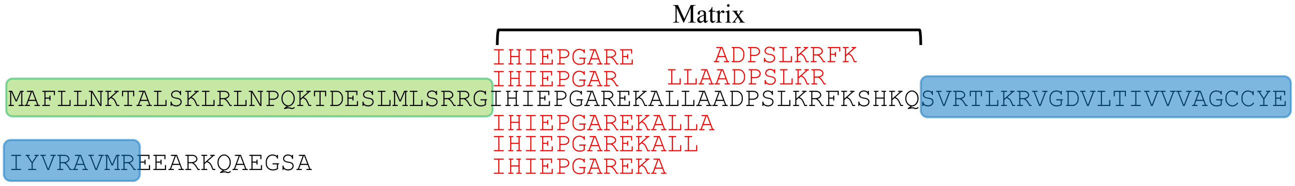



**E**

| Protein (UniProt ID) | Putative degron |
| --- | --- |
| **A0A2I7YU97** | **ISGLR▼NESSK** |
| **M1AE00** | **TSGLA GSYVE**<br>**VTVLG TSGLA** |
| **M1AY79** | **NRWIM DSRDE**<br>**TQERL DAVND** |
| **M1CKI4** | **AREKA LLAAD**<br>**KALLA ADPSL**<br>**EKALL AADPS**<br>**AREKA LLAAD**<br>**PGARE KALLA**<br>**EPGAR EKALL**<br>**PSLKR FKSHK**<br>**LKRFK SHKQS** |

**Figure S4 Localization of the released peptides of the OXPHOS complex III subunits within the parent protein sequence. (A)** Ubiquinol-cytochrome c reductase complex 6.7 kDa protein (P48505). **(B)** Cytochrome b-c1 complex subunit 8 (P46269). **(C)** Cytochrome b-c1 complex subunit 9 (P46270). **(D)** Cytochrome b-c1 complex subunit Rieske (P37841). In green, a mitochondrial presequence is highlighted; in blue, transmembrane domains are depicted; in red, identified peptides derived from the parent protein are presented. **(E)** Putative degron sequences (degradation signals) determined as 5 amino acids before and 5 amino acids after the putative cleavage site within the identified protein sequence. An arrow indicates the cleavage site.

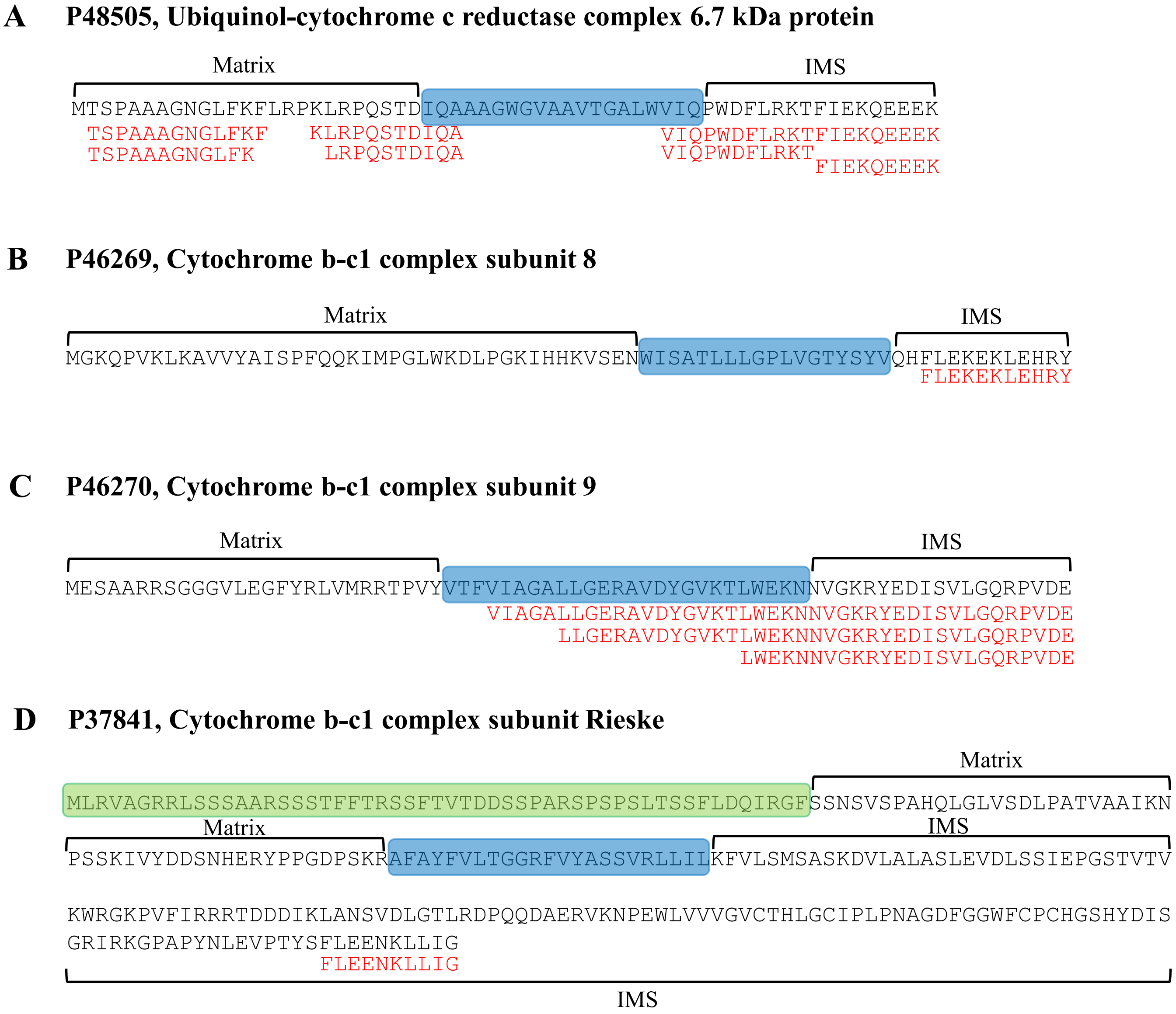

**Figure S4. *Continuation.***

**E**

| Protein (UniProt ID) | Putative degron |
| --- | --- |
| P48505 | TGALW ↓ VIQPW<br>FLRKT FIEKQ<br>TDIQA AAGWG<br>KFLRP KLRPQ<br>FLRPK LRPQS<br>GLFKF LRPKL<br>NGLFK FLRPK |
| P46269 | SYVQH FLEKE |
| P46270 | VYVTF VIAGA<br>YGVKT LWEKN<br>VIAGA LLGER |
| P37841 | VPTYS FLEEN |

**Figure S5. Localization of the released peptides of the OXPHOS complex IV subunits within the parent protein sequence.** **(A)** B12D protein (M1C9M8). **(B)** Fiber protein F15 (K7WJQ5). **(C)** Cytochrome c oxidase, probable COX6a subunit (M1D0L6). **(D)** Hypoxia-responsive family protein, similar to mitochondrial respiratory supercomplex factor 2 (RCF2) (M1ASW0). **(E)** Hypoxia-responsive family protein, similar to mitochondrial respiratory supercomplex factor 1 (RCF1) (M0ZTI1). **(F)** COX assembly factor 3 mitochondrial coiled-coil domain-containing protein (M1BCD1). **(G)** COX assembly mitochondrial protein, probable cytochrome C oxidase biogenesis factor Cmc1 (M1C8J3). In green, a mitochondrial presequence is highlighted; in blue, transmembrane domains are depicted; in red, identified peptides derived from the parent protein are presented. **(H)** Putative degron sequences (degradation signals) determined as 5 amino acids before and 5 amino acids after the putative cleavage site within the identified protein sequence. An arrow indicates the cleavage site.

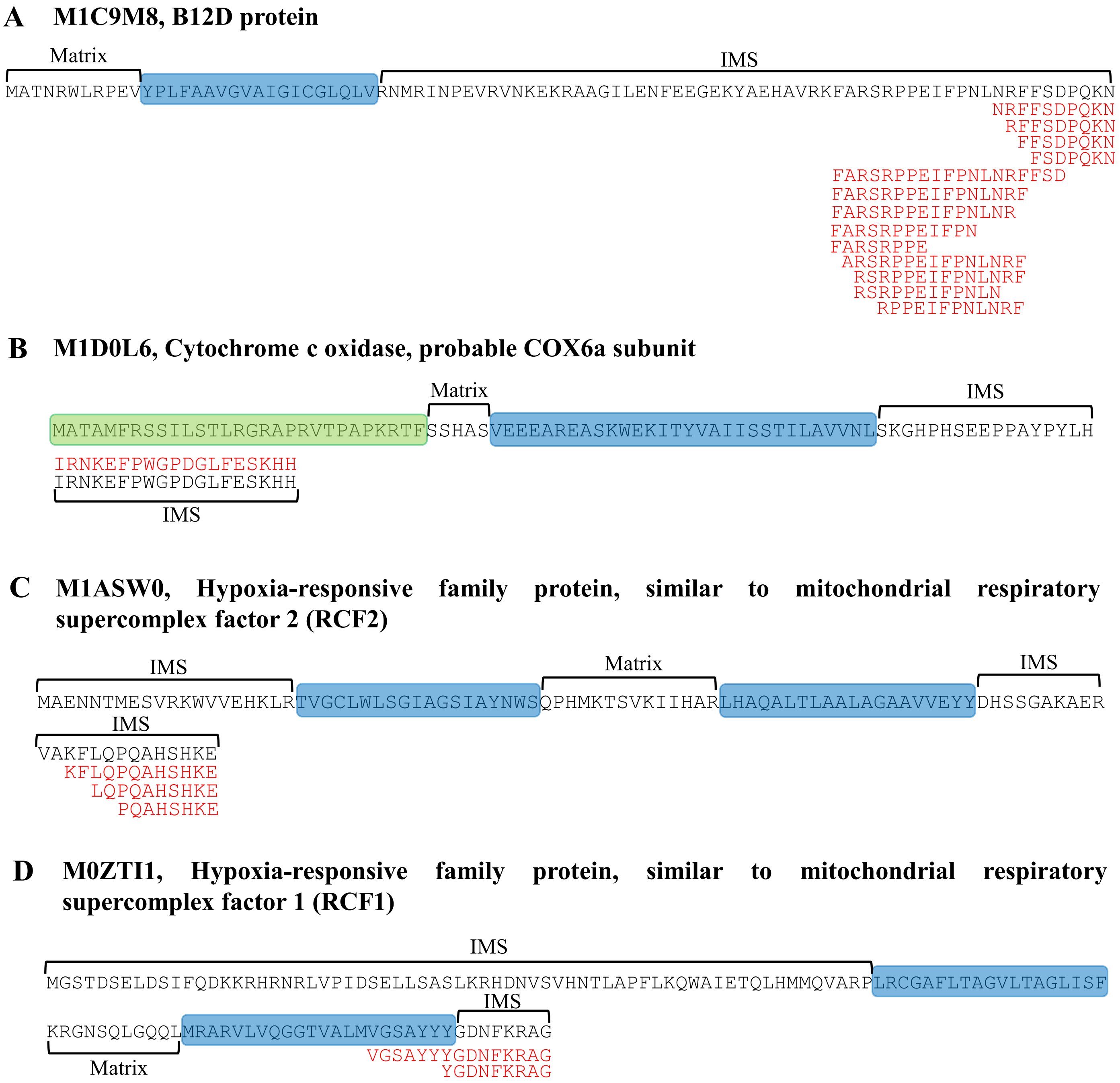

**Figure S5. *Continuation.***

### E M1BCD1, COX assembly factor 3 mitochondrial coiled-coil domain-containing protein

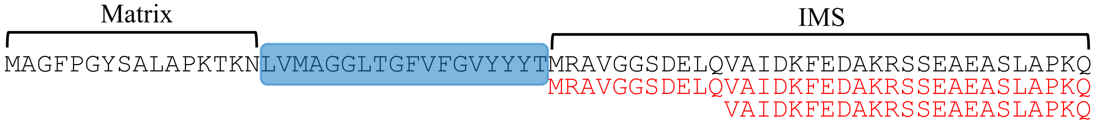



### F M1C8J3, COX assembly mitochondrial protein, probable cytochrome C oxidase biogenesis factor Cmc1

```
MGQETCEEVEEKMEDDSGDEDALRSKMKQKALKQCDRYTTKYAECASGRTISVVWQCRKQAKELNECLHQYTNDSVLEEM
KKAYMLQQNEQGSVRV
       QNEQGSVRV
```

## G

| Protein (UniProt ID) | Putative degron |
| --- | --- |
| M1C9M8 | HAVRK ▼ FARSR<br>FPNLN RFFSD<br>NLNRF FSDPQ<br>PNLNR FFSDP<br>VRKFA RSRPP<br>KFARS RPPEI<br>IFPNL NRFFS<br>FPNLN RFFSD<br>PNLNR FFSDP<br>NLNRF FSDPQ<br>AVRKF ARSRP<br>SRPPE IFPNL<br>EIFPN LNRFF<br>RFFSD PQKNX |
| M1D0L6 | YPYLH IRNKE |
| M1ASW0 | RVAKF LQPQA<br>AKFLQ PQAHS<br>AERVA KFLQP<br>RVAKF LQPQA |
| M0ZTI1 | GSAYY YGDNF<br>TVALM VGSAY |
| M1BCD1 | SDELQ VAIDK<br>VYYYT MRAVG |
| M1C8J3 | AYMLQ QNEQG |

**Figure S6. Localization of the released peptides of the OXPHOS complex V subunits within the parent protein sequence.** **(A)** ATP synthase, subunit e (M0ZN04). **(B)** Hydrogen-transporting ATP synthase, subunit g (Q3HVM3). **(C)** F1F0-ATPase inhibitor protein (M1CHU9). **(D)** ATPase inhibitor (M1C7S1). **(E)** ATPase inhibitor (M1C7S2). In green, a mitochondrial presequence is highlighted; in blue, transmembrane domains are depicted; in red, identified peptides derived from the parent protein are presented. **(F)** Putative degron sequences (degradation signals) determined as 5 amino acids before and 5 amino acids after the putative cleavage site within the identified protein sequence. An arrow indicates the cleavage site.

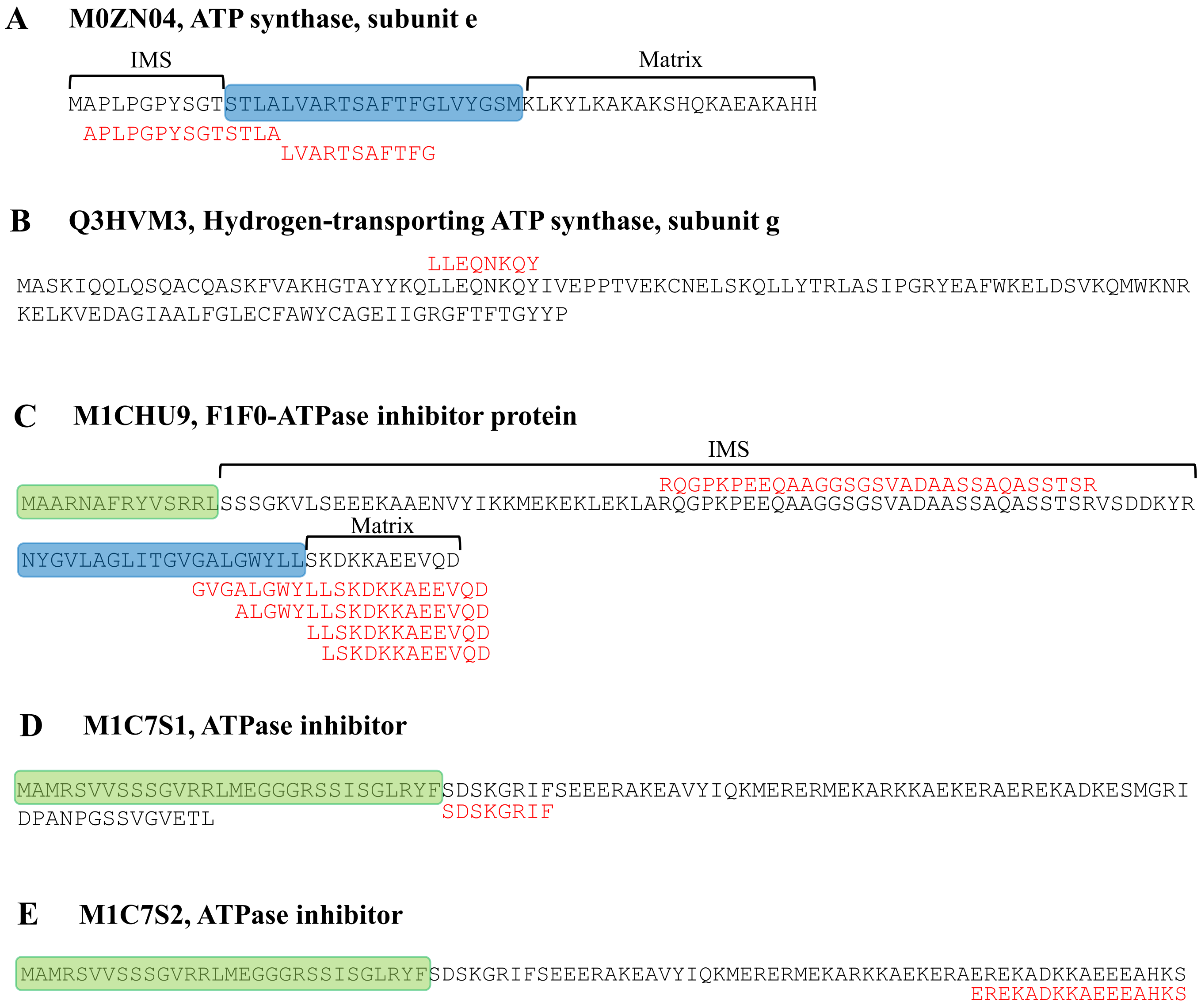

**Figure S6. *Continuation.***

**F**

| Protein (UniProt ID) | Putative degron |
| --- | --- |
| M0ZN04 | TSTLA▼LVART<br>AFTFG LVYGS |
| Q3HVM3 | AYYKQ LLEQN<br>QNKQY IVEPP |
| M1CHU9 | AGLIT GVGAL<br>LGWYL LSKDK<br>ALGWY LLSKD<br>LEKLA RQGPK<br>ITGVG ALGWY<br>SSTSR VSDDK |
| M1C7S1 | GLRYF SDSKG<br>KGRIF SEEER |
| M1C7S2 | EKERA EREKA |

**Figure S7. Localization of the released peptides of the TOM complex subunits within the parent protein sequence.** **(A)** Mitochondrial import receptor subunit TOM22 homolog 2 (M1B1N1). **(B)** Mitochondrial import receptor subunit TOM20 (P92792). **(C)** Uncharacterized protein, probable mitochondrial import receptor subunit TOM9 (Q2XTD5). In blue, transmembrane domains are depicted; in red, identified peptides derived from the parent protein are presented. **(D)** Putative degron sequences (degradation signals) determined as 5 amino acids before and 5 amino acids after the putative cleavage site within the identified protein sequence. An arrow indicates the cleavage site.

### A M1B1N1, Mitochondrial import receptor subunit TOM22 homolog 2

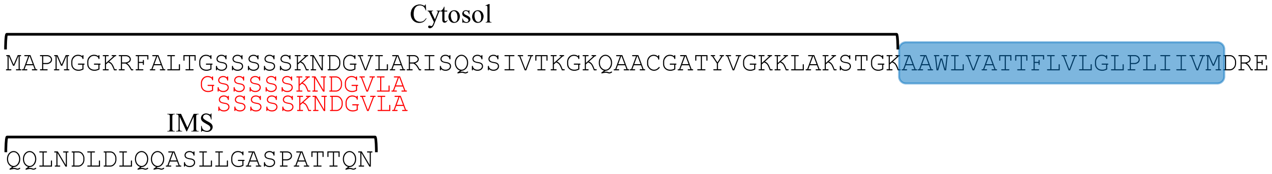


### B P92792, Mitochondrial import receptor subunit TOM20

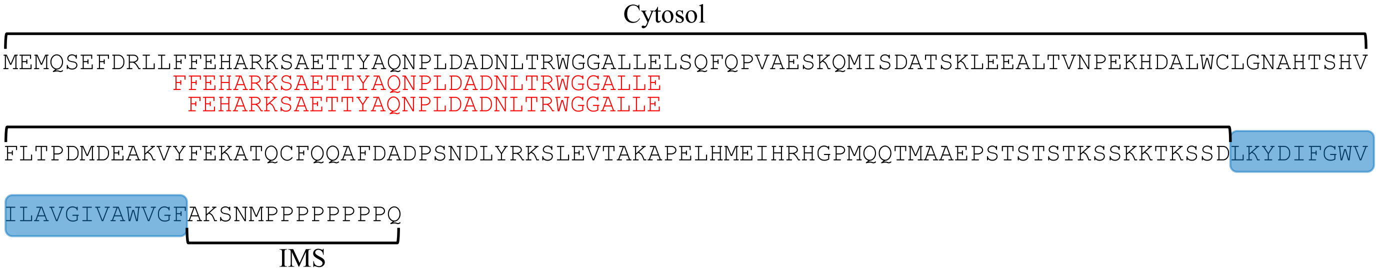


### C Q2XTD5, Uncharacterized protein, probable mitochondrial import receptor subunit TOM9

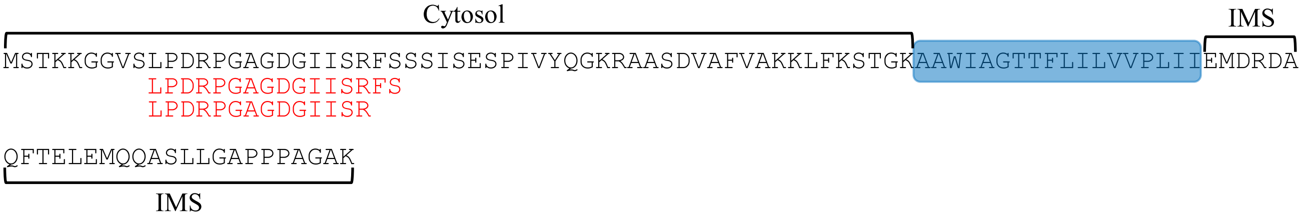


## D

| Protein (UniProt ID) | Putative degrons |
| --- | --- |
| **M1B1N1** | **RFALT ▼ GSSSS**<br>**FALTG SSSSS**<br>**DGVLA RISQS** |
| **P92792** | **FDRLL FFEHA**<br>**DRLLF FEHAR**<br>**GALLE LSQFQ** |
| **Q2XTD5** | **KGGVS LPDRP**<br>**ISRFS SSISE**<br>**GIISR FSSSI** |
