## Supplemental Table S1 for "Oxidative stress-induced mitochondrial protein degradation and peptide release"

Table S1. List of modified peptides in oxidatively stressed potato mitochondria. The list contains peptides, which decreased significantly in amount during the oxidative stress treatment (MV + KCN) relative to control and, at the same time, did not significantly change in the FCCP treatment in relation to control. The peptides are listed according to the * Ratio of oxidative treatment vs control.

| Sequence | Cleavage | Ratio* | Entry Name | Protein Name |
| --- | --- | --- | --- | --- |
| FETEENNGVAHFLEHMIFK | Tryptic | 0.364 | Q9T2S9_SOLTU | Cytochrome C reductase-processing peptidase subunit I, MPP subunit I, P55 |
| STHSLRPTSPK | Tryptic | 0.39 | M1AFV5_SOLTU | AMP deaminase, 3.5.4.6 |
| GANLVPLLGIDV | Semi-tryptic | 0.422 | M1BDU1_SOLTU | Superoxide dismutase, 1.15.1.1 |
| LMWSTQFENFLATK | Tryptic | 0.461 | M1CNJ1_SOLTU | 2-oxoglutarate dehydrogenase, mitochondrial, 1.2.4.2, 2-oxoglutarate dehydrogenase complex component E1 |
| AMVAAGALVR | Semi-tryptic | 0.47 | Q2V987_SOLTU | Transcription factor APFI-like |
| TIHFWAPTFK | Tryptic | 0.472 | M1B0U2_SOLTU | Mitochondrial pyruvate carrier |
| MVPFAGWSMPIQYK | Tryptic | 0.486 | M1BCZ5_SOLTU | Aminomethyltransferase, 2.1.2.10, Glycine cleavage system T protein |
| GLTPFATHLTLK | Tryptic | 0.507 | M1ARF9_SOLTU | Mitochondrial substrate carrier family protein |
| DLQMVHLTLR | Tryptic | 0.508 | M1BED7_SOLTU | Prohibitin |
| NVVIFGLPGAYTGVCSMQHVPSYK | Tryptic | 0.511 | M1AHZ8_SOLTU | Glutaredoxin-dependent peroxiredoxin, 1.11.1.25 |
| TGHALLHTLYGQAMK | Tryptic | 0.521 | M1B744_SOLTU | Succinate dehydrogenase [ubiquinone] flavoprotein subunit, mitochondrial, 1.3.5.1 |
| GGHGPNPFTTAGHQDRPNGYLFNR | Tryptic | 0.531 | M1AYE0_SOLTU | NADH-ubiquinone oxidoreductase ESSS subunit |
| YHGHSMSDPGSTYR | Tryptic | 0.552 | Q3HVN3_SOLTU | Pyruvate dehydrogenase E1 component subunit alpha, 1.2.4.1 |
| WGTVDILINNAGITR | Tryptic | 0.571 | M1CKC6_SOLTU | 3-oxoacyl-[acyl-carrier-protein] reductase, 1.1.1.100 |
| VFGGTTPSTITNTDWWK | Tryptic | 0.572 | M1CLN0_SOLTU | ATOZI1 |
| SKFETLVNHLIER | Tryptic | 0.573 | M0ZU26_SOLTU | Heat shock 70 kDa protein, mitochondrial |
| VFGGTTPHTVANNEWWK | Tryptic | 0.587 | M1C6M1_SOLTU | ATOZI1 |
| ALLHSSHMFHEAQHSFANHGVK | Tryptic | 0.607 | Q9FEN7_SOLTU | Dihydrolipoyl dehydrogenase, 1.8.1.4 |
| DLHDKEFK | Tryptic | 0.61 | M1CXW5_SOLTU | Copper ion binding protein |
| KELGGLIEDLR | Tryptic | 0.615 | M0ZNQ8_SOLTU | Membrane lipoprotein |
| EIVALSGAHTLGR | Tryptic | 0.626 | M0ZJY9_SOLTU | Thylakoid-bound ascorbate peroxidase 6 |
| LQIPIVGLVDSSMPLDIYK | Tryptic | 0.627 | Q1W7E2_SOLTU | Mitochondrial small ribosomal subunit protein |
| AVTLIPGDGVGPLVTDSVEQVMQAMK | Tryptic | 0.63 | M0ZMF9_SOLTU | NAD-dependent isocitrate dehydrogenase |
| GPEWFASFGR | Tryptic | 0.652 | Q43840_SOLTU | NADH dehydrogenase [ubiquinone] flavoprotein 1, mitochondrial, 7.1.1.2 |
| SPAPAFII | Tryptic | 0.652 | M0ZK00_SOLTU | Uncharacterized protein |
| SISGVTENGYYVITPLMPLANDPK | Tryptic | 0.654 | M1A4U7_SOLTU | SURF1-like protein |
| GPTPEPLCQVMLR | Tryptic | 0.671 | M0ZHD0_SOLTU | lactoylglutathione lyase, 4.4.1.5, Glyoxalase I |
| STAADHAASHIGK | Tryptic | 0.673 | M1AXM8_SOLTU | Phytoene synthase |
| PATPSSIPSK | Semi-tryptic | 0.68 | M1CN05_SOLTU | ATP synthase subunit delta', mitochondrial |
| YTAGISVTKPDSCAAIILGDK | Tryptic | 0.68 | Q5CZ53_SOLTU | Pom30 protein |
| EIIYDVGPMPLGWK | Tryptic | 0.682 | M1D6K3_SOLTU | P5CDH1 |
| HIPDLHVLISTPFHPAYVTAER | Tryptic | 0.683 | M0ZI98_SOLTU | Formate dehydrogenase, mitochondrial, FDH, 1.17.1.9, NAD-dependent formate dehydrogenase |
| VNNFGTATALIQHEWRPK | Tryptic | 0.684 | Q38JH7_SOLTU | Uncharacterized protein |
| MVLTMPSYTSMER | Tryptic | 0.688 | M0ZG74_SOLTU | Cysteine synthase |
| FDMGGAAAVLGAAK | Tryptic | 0.689 | M1AD62_SOLTU | Neutral leucine aminopeptidase preprotein |
| ATIANMSPEYGATMGFFPVDHVTLQYLK | Tryptic | 0.694 | M1AGW9_SOLTU | Aconitate hydratase, Aconitase, 4.2.1.3 |
| SPFEINPSEESR | Tryptic | 0.694 | M0ZL20_SOLTU | Outer envelope membrane protein |
| EHMIYTYDALK | Tryptic | 0.698 | M0ZHB0_SOLTU | Mitochondrial-processing peptidase subunit alpha |
| GSSASFPDVMMAK | Tryptic | 0.701 | M1AFV5_SOLTU | AMP deaminase, 3.5.4.6 |
| GIVPLWGR | Tryptic | 0.71 | M1CKP4_SOLTU | Mitochondrial phosphate carrier protein |
| GLVPLWGR | Tryptic | 0.71 | M1BSN6_SOLTU | Mitochondrial phosphate carrier protein |
| HMEGFGVHAYQLINK | Tryptic | 0.721 | Q6RFS8_SOLTU | Catalase, 1.11.1.6 |
| MQPDAEGK | Tryptic | 0.723 | Q43649_SOLTU | Oxoglutarate malate translocator |
| FSITTYSPTGVVITSSGSK | Tryptic | 0.724 | VDAC1_SOLTU | Mitochondrial outer membrane protein porin of 34 kDa, POM 34, Voltage-dependent anion-selective channel protein, VDAC |
| ATIANMAPEYGATMGFFPVDHVTLEYLK | Tryptic | 0.731 | M1CTR3_SOLTU | Aconitate hydratase, Aconitase, 4.2.1.3 |
| AGMGLPVGK | Tryptic | 0.732 | M1A0Y2_SOLTU | NADH dehydrogenase [ubiquinone] 1 beta subcomplex subunit 8, mitochondrial |
| ENPVMIYMK | Tryptic | 0.742 | M1CRY0_SOLTU | Monothiol glutaredoxin-4 |
| SNYMSAGQISVPIVFR | Tryptic | 0.749 | M1CK73_SOLTU | Pyruvate dehydrogenase E1 component subunit beta, 1.2.4.1 |
| GGTSIEDLAEKFPDMIIK | Tryptic | 0.75 | Q3HRW0_SOLTU | Succinate-CoA ligase subunit beta, 6.2.1.- |
| MILTMPSYTSLER | Tryptic | 0.753 | M1A7Z6_SOLTU | Cysteine synthase, 2.5.1.47 |
| AGMVNLALMDK | Tryptic | 0.753 | M1AEF2_SOLTU | L-galactono-1,4-lactone dehydrogenase protein |
| VAINELAESVMAFNTNYK | Tryptic | 0.755 | Q9T2S9_SOLTU | Cytochrome C reductase-processing peptidase subunit I, MPP subunit I, P55 |
| IPTGELWAGNPAR | Tryptic | 0.763 | M1B839_SOLTU | Protein yrdA |
| SLTVQTGGGESGEGSSK | Tryptic | 0.767 | K7VKC8_SOLTU | Auxin repressed/dormancy associated protein |
| GEGAPECDK | Tryptic | 0.773 | M1D1D2_SOLTU | Cytochrome C oxidase polypeptide vib |
| KGGTSIEDLAEKFPDMIIK | Tryptic | 0.774 | Q3HRW0_SOLTU | Succinate-CoA ligase subunit beta, 6.2.1.- |
| SPPIMCVAACELFGGNR | Tryptic | 0.783 | M0ZS71_SOLTU | Geranyl geranyl pyrophosphate synthase |
| AFMESELPALK | Tryptic | 0.788 | M1C6C4_SOLTU | Large ribosomal subunit protein mL43 |
| AMQLMTDNR | Tryptic | 0.788 | M1BT60_SOLTU | CBS domain-containing protein |
| IINEPTAAALSYGMNSK | Tryptic | 0.789 | M1AQ31_SOLTU | Heat shock 70 kDa protein, mitochondrial |
| IYVCDINPNMLGVGK | Tryptic | 0.792 | M1D2P6_SOLTU | 2-methoxy-6-polyprenyl-1,4-benzoquinol methylase, mitochondrial, 2.1.1.201, Ubiquinone biosynthesis methyltransferase COQ5 |
| AVVVHADPDDLGK | Tryptic | 0.807 | Q9AT13_SOLTU | superoxide dismutase, 1.15.1.1 |
| DILDINFPEGPFGTK | Tryptic | 0.814 | M1CSG7_SOLTU | Cytochrome c oxidase family protein |
| DNGMHALIIYDDLSK | Tryptic | 0.818 | M1B325_SOLTU | ATP synthase subunit alpha, mitochondrial |
| SIPHVMEVYNLHDVVSPSQLR | Tryptic | 0.82 | M1CEF7_SOLTU | NADH ubiquinone oxidoreductase B14 subunit |
| LNQTSILVQR | Tryptic | 0.843 | Q30CB8_SOLTU | Cytochrome c oxidase subunit 2 |
| VSPPSPFTVVK | Tryptic | 0.847 | M0ZKB7_SOLTU | Mitochondrial glycoprotein |
| GKGPGLYTEIGK | Tryptic | 0.848 | VDAC1_SOLTU | Mitochondrial outer membrane protein porin of 34 kDa, POM 34, Voltage-dependent anion-selective channel protein, VDAC |
| SLFTISGEVDTK | Tryptic | 0.861 | Q38JH7_SOLTU | Uncharacterized protein |
